# Activation of peri-hippocampal mast cells induces microglial phagocytosis of oligodendrocytes with effects on schizophrenia-relevant outcomes

**DOI:** 10.64898/2026.12.03.771098

**Authors:** Matthew R. Bruce, Efthymia Kokkinou, Aidan L. Pham, Aarsh Shah, Erika L. Pearce, Margaret M. McCarthy

## Abstract

Early life immune activation, including allergy, is linked to higher risk of neurodevelopmental disorders (NDDs). Interestingly, a uniquely proliferative CNS-resident mast cell population transiently occupies the peri-hippocampal area during the first two postnatal weeks in rodents. Pharmacological activation of peri-hippocampal mast cells (phMCs) between postnatal days 5-7 by intracerebroventricular (i.c.v.) infusion of the degranulating agent c48/80, increased brain myeloid cell number as well as activation state and decreased the number of mature hippocampal oligodendrocytes (mOLs). Loss of mOLs was preceded by increased microglial phagocytosis of hippocampal oligodendrocyte precursor cells (OPCs) and upregulation of interferon-response genes. Similar outcomes were seen following peripheral exposure to the viral mimetic Poly I:C, but not LPS, supporting a viral-response phenotype to mast cell degranulation. Long-term effects included a reduction in parvalbumin-expressing interneurons and deficits in pre-pulse inhibition behavior, endpoints seen in patients with schizophrenia. These data suggest that phMC activation induces microglial phagocytosis of hippocampal OPCs, impacting mOL number and schizophrenia-relevant outcomes.

## Introduction

Historical theories on central nervous system (CNS) immune privilege have been replaced by the knowledge that immune cells are actively recruited to, and develop within, the confines of the skull ^1, 2^. Evidence also supports that brain immune cell composition exhibits developmental regulation and regional specificity during early life ^3, 4^. One CNS-resident immune cell type displaying a distinct developmental trajectory are mast cells (MCs) ^3, 5, 6^. While MC residency in the dural meninges shows little fluctuation over time, leptomeningeal MCs, including peri-hippocampal MCs (phMCs), seed the CNS during the perinatal period then abruptly leave by the end of the second postnatal week ^7, 8^. This curiously dynamic period of residency led us to question the role and function of phMCs during early life.

Numerous developmental processes occur in the CNS across the first two postnatal weeks including synaptogenesis, gliogenesis, and myelination ^9^. Myelination requires a stepwise process of oligodendrocyte maturation that is known to involve microglia, the tissue-resident macrophages of the brain, and be sensitive to inflammation ^10, 11, 12^. Importantly, MCs can program microglia through the secretion of factors such as histamine, proteases, and cytokines ^13, 14^ leading to long-lasting effects on behavior ^5^. Systemic immune activation can also induce CNS-specific immune imprinting, even under conditions of sterile inflammation ^15^. This immune activation during early life has been linked to higher risk ratios for neurodevelopmental disorder (NDDs), including autism spectrum disorder (ASD) ^16^ and schizophrenia ^17^, with timing and severity of exposure thought to relate to specific outcomes ^18, 19^. However, the mechanisms through which peripheral inflammation is relayed to the CNS and how this may change across the lifespan remain open questions.

In the current study we investigate the impact of neonatal brain MC activation on the CNS immune profile, finding that phMC activation leads to increased expression of interferon-response genes in microglia and aberrant phagocytosis of OPCs in the hippocampus, relating to lower numbers of mature oligodendrocytes (mOLs) later in development. We also find that peripheral exposure to polyinosinic:polycytidylic acid (poly I:C), but not lipopolysaccharide (LPS), resulted in a similar, MC-dependent reduction in mOLs. Finally, neonatal activation of phMCs led to deficits in pre-pulse inhibition (PPI) in adulthood that may stem from effects on hippocampal parvalbumin interneurons. Taken together, our data support that phMC activation impacts oligodendrocyte development and highlight that phMCs act to amplify peripheral inflammation in a context-dependent manner with effects on schizophrenia-relevant outcomes.

## Results

### Repeated phMC activation results in brain myeloid cell influx

Our lab has previously shown that activation of phMCs on postnatal day 2 (P2) results in the influx of immune infiltrates into the hippocampus, peaking at 40hrs following stimulation and resolving by 90hrs^8^. However, realistic exposure to MC activating agents including toxins, specific immune factors, and certain drugs ^20^ is commonly chronic, reflecting continuous environmental exposure. Therefore, we sought to develop a model of repeated MC stimulation to examine whether differences were apparent in the timing and magnitude of immune cell infiltration into the brain. To do this we administered the selective degranulating agent c48/80 i.c.v. between the ages of P5-7 to neonatal Sprague Dawley rat pups to induce phMC degranulation leading up to peak MC density in the peri-hippocampal region ^3, 6, 8^. We then collected brain tissue and performed spectral flow cytometry and immunohistochemistry (IHC) to determine the extent of immune infiltrates from 3hrs following the final stimulation to more than a week later (Fig. 1A). Shortly following the final stimulation (P7+3hrs) we observed a dramatic increase in the number of myeloid cells (CD45+CD11b+ non-microglia) in the hippocampus of c48/80-treated rat pups compared to saline-treated control animals (Figs. 1B & C). Subclassification of infiltrating myeloid cells revealed that this increase was predominantly driven by the influx of classical monocytes (CD43-HIS48+) and neutrophils (CD43+SSC^hi^) (Fig. 1D). Myeloid cell infiltration appeared highest at the P7+3hr time point and gradually decreased across time until P12 (Fig. 1E). Full gating strategy for immune infiltrates is presented in the supplemental data (Fig. S1A). Expanding beyond infiltrating myeloid cells, we observed that microglial cells (CD45intCD11b+) were increased in number at P9, 48hrs following phMC stimulation (Fig. 1F). This finding was corroborated by IHC analysis of IBA1 staining within the hippocampus, where significantly higher numbers of IBA1+ cells were seen at P9 alongside an increase in CD68 volume, supporting effects on microglia following phMC degranulation (Figs. 1G & H). A significant increase in NK cells and T cells was also observed at P9 following c48/80 treatment, but no effect on MC number was apparent (Fig. S1B). Across all cell types characterized, immune cell infiltration appeared to resolve by P15. Given the extensive immune cell infiltration at P9 and the concomitant increase and activation of microglia, we sought to characterize the local transcriptional response. Analysis of bulk hippocampal tissue at P9 by Nanostring revealed an upregulation of transcripts enriched in macrophages such as *TREM2*, *CD68*, and *C3AR1* along with differential expression of a variety of complement factors by treatment and sex (Figs 1I & J). Taken together, these findings corroborate and expand upon previous observations of myeloid cell influx following acute brain MC degranulation and highlight expansion and activation of microglia within the hippocampus following phMC activation.

**Figure 1.**
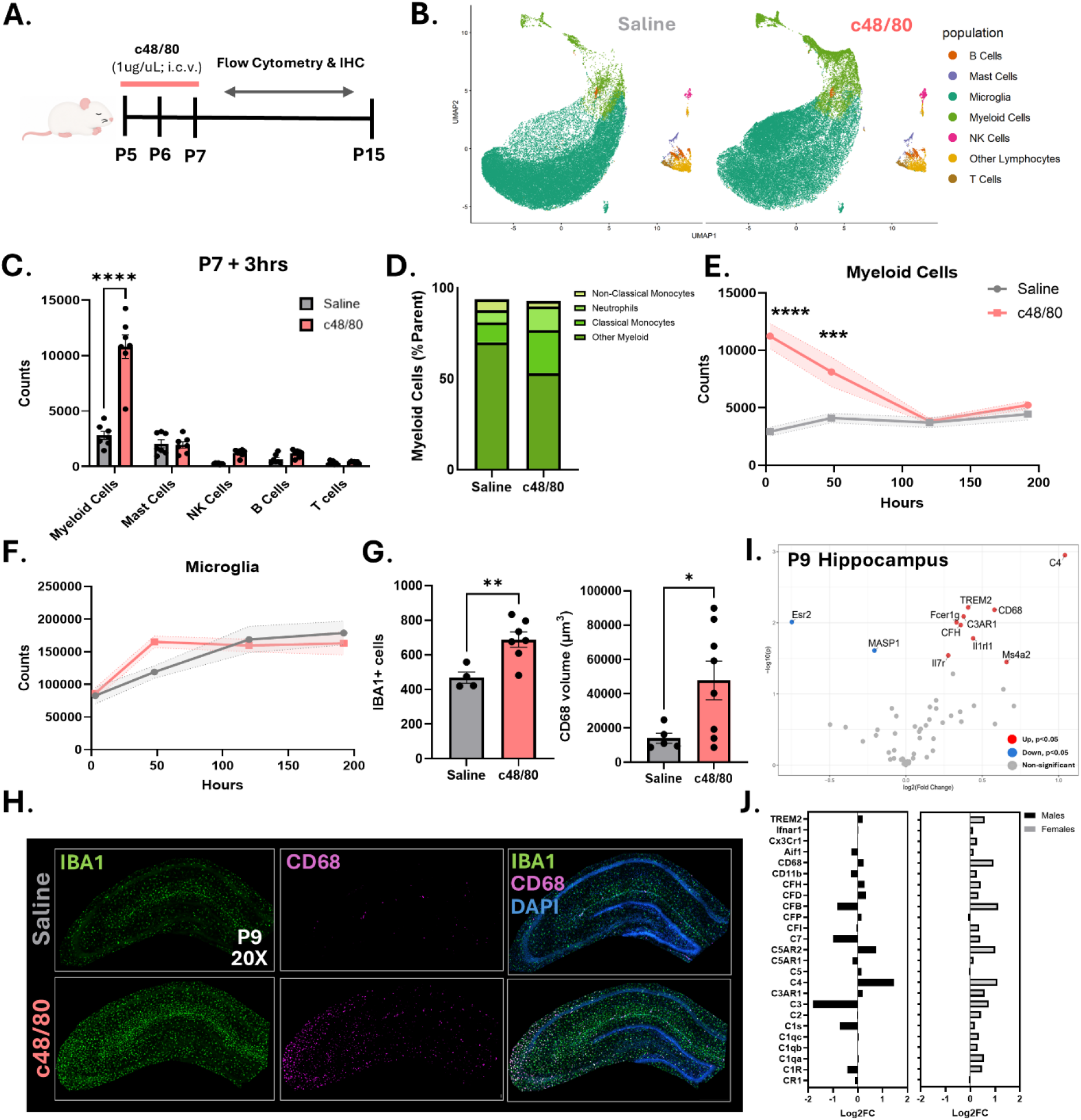
Degranulation of phMCs results in myeloid cell influx and microglial activation. **A.** Experimental schematic of neonatal phMC activation. **B.** Representative UMAPs of flow cytometric data from P7+3hrs characterizing immune cell populations following either Saline or c48/80 treatment i.c.v. **C.** Bar chart displaying counts for main immune cell populations from P7+3hr time point. N=6-7 per treatment. (ANOVA; F(4, 60)=38.28). **D.** Stacked bar chart showing breakdown of infiltrating myeloid cells by cell type. **E.** Longitudinal analysis of non-microglia myeloid cell counts from P7+3hrs to P15. N=5-8 per treatment (ANOVA; F(3,53)=16.57). **F.** Longitudinal analysis of microglial cell counts from P7+3hrs to P15. N=6-7 per treatment (ANOVA; F(3,53)=1.89). **G.** IHC analysis of hippocampal IBA1+ cell counts and total CD68 volume at P9. N=5-8 per treatment. (p<0.05, Student’s t-test). **H.** Representative IHC images of hippocampal IBA1 and CD68 staining between Saline and c48/80 treatment acquired at 20x magnification. **I.** Volcano plot of DE transcripts by Nanostring on P9 bulk hippocampal RNA, plotted as c48/80 vs control. Data based on analysis using Limma. Red or blue dots represent DE transcripts that are up or down, respectively, considering a cutoff of p<0.05. Gray color represents non-significant transcripts. **J.** Macrophage and complement-related transcripts from Nanostring split by sex. N=4 animals per treatment per sex. Data shown as mean +/- SEM. *=p<0.05, **=p<0.01, ***=p<0.001, ****=p<0.0001.

### Hippocampal oligodendrocyte numbers decrease following phMC degranulation

Previously published bulk RNAseq data from our group exploring differentially expressed transcripts between phMCs and MCs across other regions including the skin, bone marrow, and hypothalamus, revealed that phMCs exhibited enrichment for molecules involved in thyroid hormone and retinoic acid signaling ^8^ (Fig. 2A). Both families of signaling molecules are known to be involved in oligodendrocyte development ^21^ and MCs are competent to store, release, and regulate these factors ^22^. Since the timeline of phMC residency (∼P0-14) overlaps with the onset of myelination in the neonatal brain, and pharmacologic degranulation of phMCs induces the activation of microglia, cells known to regulate oligodendrocyte numbers via developmental phagocytosis ^23^, we sought to determine whether phMC activation may result in effects on oligodendrocyte development. Longitudinal analysis of oligodendrocyte numbers in the corpus callosum (CC), between P9-P15 (48hrs to >7days following phMC activation), revealed no changes in oligodendrocyte progenitor cells (OPCs; PDGFRα+), pre-myelinating oligodendrocytes (iOLs; BCAS1+), or mature oligodendrocytes (mOLs; CC1+), despite an increase in the number of IBA1+ cells and CD68 volume in the CC at P9 similar to that seen in the hippocampus (Figs. S2A-C). However, the number of oligodendrocytes in the hippocampus decreased across the same period. At P15, a decrease in both iOLs and mOLs cells were observed in the hippocampus of c48/80 treated rats compared to controls, with no apparent difference in the number of OPCs at this timepoint (Fig. 2B). To confirm that CC1+ cells were indeed mOLs, we cross-validated CC1 reactivity against another mOL marker, ASPA. Dual immunostaining for both CC1 and ASPA in the rat hippocampus at P15 confirmed nearly 90% overlap in reactivity (Fig. S2D). Next, to evaluate whether the observed drop in mature/maturing oligodendrocytes relates to altered functional output of oligodendrocytes, we examined the expression of myelin basic protein (MBP) between c48/80 treated animals and controls. However, no differences were seen in MBP levels in hippocampal tissue following phMC activation by either ELISA (Fig. 2C) or IHC at P15 (Fig. S2E) or P21 (Fig. S2F). To evaluate whether the effects of phMC degranulation on myelin lipids may be more nuanced, we conducted bulk lipidomic analysis of hippocampal tissue at P15 from c48/80 treated rat pups or saline control animals. However, we did not detect any differences in total lipid content within the hippocampus following c48/80 treatment (Fig. 2D) or in lipid subclasses known to be myelin-enriched (Fig. S2G). Longitudinal analysis of mOL numbers found that the treatment-dependent drop in mOLs normalized by P21 (Fig S2H). Suggesting that the effects of phMC activation on oligodendrocytes were transient and did not affect myelination across this timeframe.

**Figure 2.**
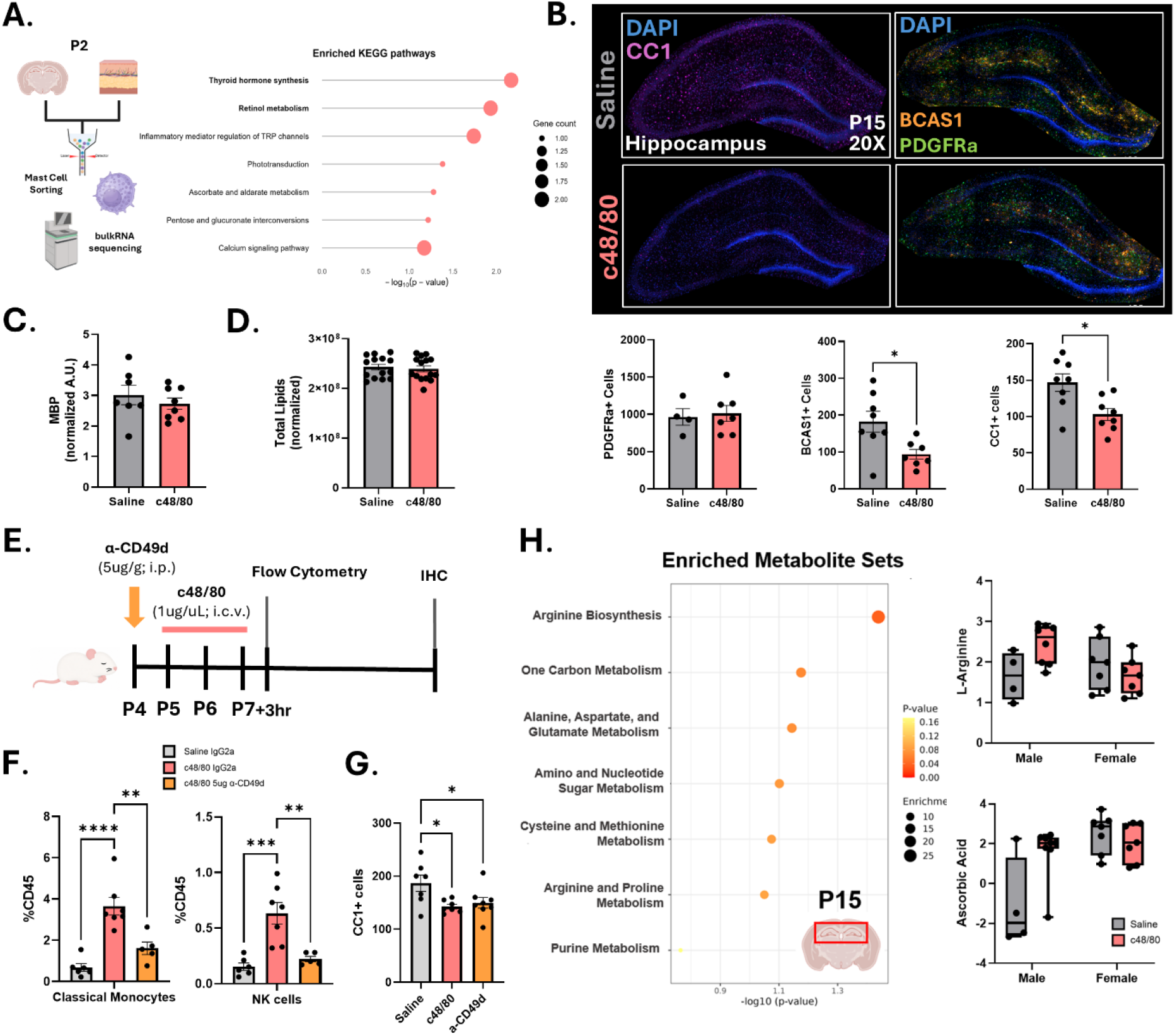
phMC activation reduces oligodendrocyte number in the developing hippocampus. **A.** KEGG enrichment analysis of previously published P2 bulk RNAseq data ^8^ comparing DE genes between phMCs and other MC populations. **B.** Representative IHC images of oligodendrocyte markers in the hippocampus with bar charts displaying cell counts normalized for area for OPCs (PDGFRa+ cells), intermediate oligodendrocytes (BCAS1+), and mature oligodendrocytes (CC1+) by treatment condition (Student’s t-test, *=p<0.05). **C.** ELISA analysis of MBP from P15 hippocampal lysates. N=7-8 per group. **D.** Bulk lipidomic analysis of P15 hippocampal extracts. N=14-15 per group. **E.** Experimental schematic for anti-CD49d blockade. **F.** Immune cell infiltration between control and treatments expressed as %CD45. N=5-7 per group (ANOVA; Classical Monocytes (F(2,15)=21.24), NK cells (F(2,15)=14.88). **G.** IHC analysis of mature oligodendrocytes (CC1+ cells), normalized by area. N=7-8 per group (ANOVA; F(2,19)=4.605). Data shown as mean +/- SEM. *=p<0.05, **=p<0.01, ***=p<0.001, ****=p<0.0001. **H.** KEGG enrichment heatmap for enriched metabolite sets from bulk metabolomic analysis of P15 hippocampal extracts and box-plots of selected metabolites increased in response to treatment (p<0.05). N=4-7 per group. Box and whisker plots represented by min to max values.

Given that phMC activation results in the influx of peripheral immune cells as well as an increase in number and activation state of tissue-resident macrophages, we wanted to disentangle whether the decrease seen in mOLs was a byproduct of inflammatory immune cell infiltration or resultant from local signaling. To accomplish this, we pre-treated rat pups intraperitoneally (i.p.) with an anti-CD49d antibody, prior to phMC activation with c48/80, to block subsequent immune cell extravasation into the CNS (Fig. 2E). Pre-treatment with anti-CD49d antibodies significantly reduced monocyte and NK cell influx into the hippocampus (Fig. 2F) but did not ameliorate the mOL loss at P15 (Fig. 2G), supporting that the reduction in mOLs following phMC activation is dependent on local signaling rather than inflammation induced by peripheral immune cell influx. Oligodendrocyte maturation is known to be highly sensitive to oxidative stress ^24^. Therefore, we examined whether metabolic dysregulation may constitute a local tissue mechanism contributing to the decrease in mOLs. To do this we conducted unbiased bulk metabolomic profiling of P15 hippocampal tissue. Analysis revealed minor differences in response to treatment when sexes were considered jointly due to a strong effect of sex on a range of hippocampal metabolites, including NAAG and GlcNAc. However, examination of treatment x sex interactions revealed upregulation of metabolites involved in arginine biosynthesis (p<0.05; KEGG enrichment) with top hits including ascorbic acid and l-arginine (Fig. 2H). Altogether, these data support that phMC activation results in a decrease in mature oligodendrocytes, but not myelin, that is dependent on local signaling and may involve mechanisms of oxidative stress.

### Microglial phagocytosis of hippocampal OPCs precedes loss of mature OLs

To understand the time course of hippocampal OL loss in response to phMC activation, we conducted longitudinal characterization of OL lineage cells from P9-P15 using IHC. We observed that the drop in hippocampal iOL/mOL numbers at P15 was preceded by a significant decrease in OPCs at P12 (Fig. 3A). Given that our previous data implicates a local mechanism of OL loss coupled with an increase in phagocytic activity, by proxy of increased CD68 immunoreactivity and expression of transcripts for phagocytic receptors at P9, we hypothesized that microglia may play a role in OPC loss through aberrant phagocytosis of OPCs in the developing hippocampus following phMC activation. In support of this, an increase in the percent colocalization between the microglial marker, IBA1, and the OL-lineage transcription factor SOX10 was observed in c48/80 treated animals compared to controls at P12 (Figs. 3B & C), indicating that microglia are in contact with or actively phagocytosis OLs. Indeed, there were many instances where microglia appeared to engulf SOX10+ nuclei within the hippocampus (Fig. 3B (arrowheads) & Fig. S3A). To strengthen the claim that microglia are actively phagocytosing OLs in the developing hippocampus following phMC activation, we used an orthogonal method of flow cytometry-based analysis of phagocytosis known as FEAST ^25^ (Fig. 3D). This method utilizes multiple rounds of fixation to capture microglia that have phagocytosed material *in vivo*. Analysis of hippocampal lysates at P12 using the FEAST method revealed an increase in the percentage of microglia (CD45intCD11b+ cells) positive for the OPC marker, PDGFRα (Figs. 3E & F). Importantly, no change in the number or percentage of microglia was observed in response to treatment at P12 (Fig. S3B), consistent with longitudinal flow cytometric data (Fig. 1F). Representative flow gating for FEAST method is available in supplemental data (Fig. S3C). These data support that microglia phagocytose OPCs following phMC activation that relates to a reduction in mature oligodendrocytes later in development.

**Figure 3.**
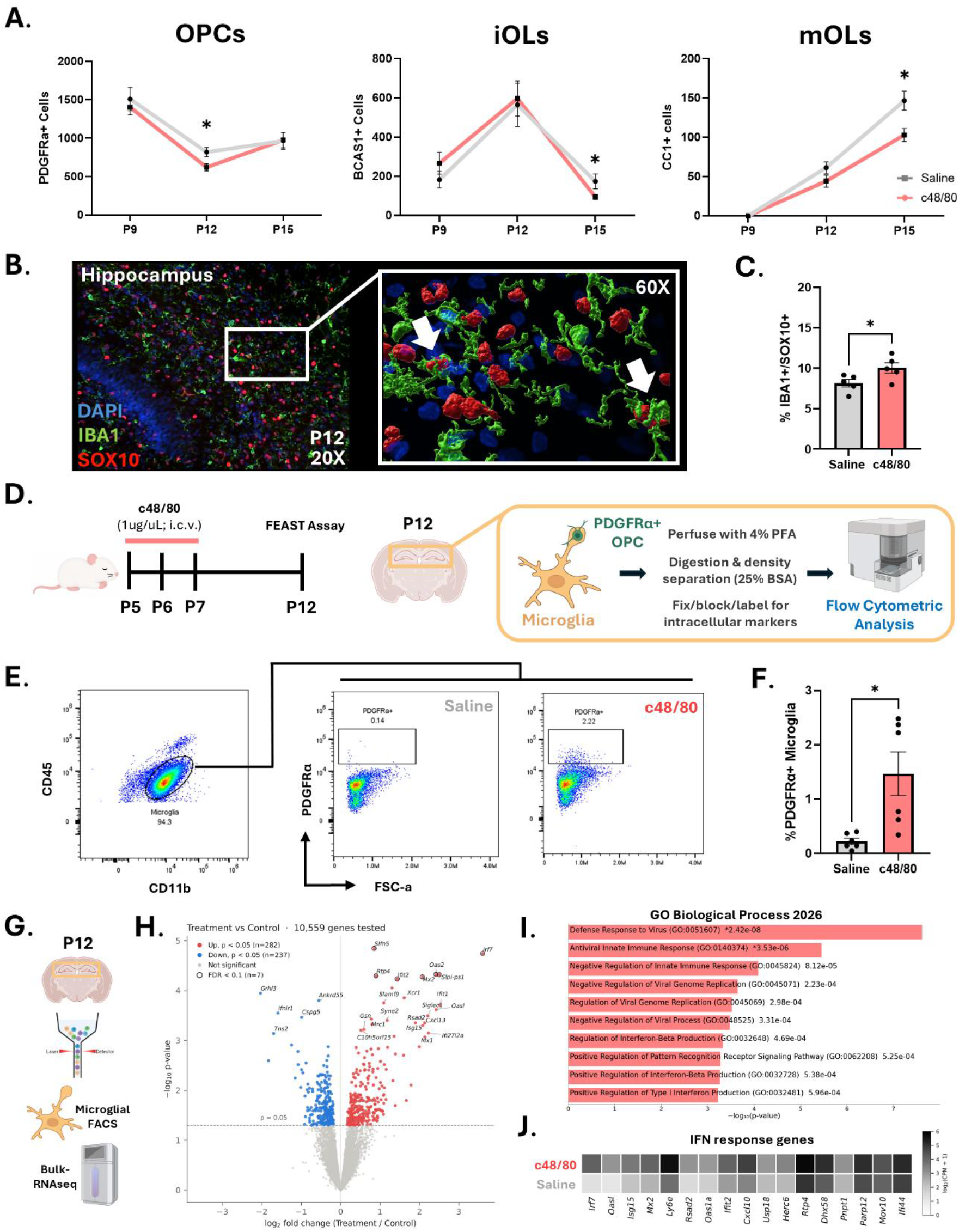
Microglia display an interferon-response phenotype and phagocytose hippocampal oligodendrocytes following phMC activation. **A.** Characterization of hippocampal oligodendrocyte lineage cells from P9 to P15 plotted longitudinally by treatment. N=4-9 per group (p<0.05, Student’s t-test). **B.** Representative image of staining for the oligodendrocyte lineage-defining transcription factor, SOX10, alongside IBA1 and DAPI in the hippocampus of a c48/80 treated animal at P12. Showed at 20X and 60X magnification. White arrows in inset image identify instances of microglial phagocytosis of SOX10+ nuclei. **C.** Quantification of the percentage of IBA1+ cells that were in contact with SOX10+ nuclei. (p<0.05, Student’s t-test). **D.** Schematic for FEAST flow to examine microglial phagocytosis of OPCs. **E.** Representative flow plots for microglia and PDGFRα internalization. Microglia were pre-gated as single, live, CD45+ cells then as CD45intCD11b+. **F.** Quantification for the percentage of PDGFRα+ microglia by treatment. N=6 per group (p<0.05, Student’s t-test). Data shown as mean +/- SEM. *=p<0.05. **G.** Pipeline for FACS-isolation of microglia and sequencing from P12 hippocampus. **H.** Volcano plot comparing microglia DE genes between c48/80-treated animals and saline controls. Dot color represents directionality of differential expression at the p<0.05 level (red=up, blue=down; c48/80 vs control). Encircled dots represent transcripts at FDR<0.1. **I.** GO biological process analysis for upregulated genes (p<0.05) from microglia of c48/80-treated animals. **J.** Heatmap of interferon response genes between treatment and control.

### Transcriptional analysis of microglia reveals an interferon-stimulated phenotype

To explore whether cell-specific transcriptional changes within microglia may drive phagocytosis of hippocampal OPCs, we performed bulk RNAseq profiling of sorted microglia (CD45intCD11b+; Fig. S3D) from hippocampi of c48/80-treated animals or controls collected on P12 (Fig. 3G). Differential expression (DE) analysis of microglial transcripts revealed 519 DE transcripts (282 up, 237 down; p<0.05 level) in c48/80-treated animals (Fig. 3H). Significant enrichment was seen for gene transcripts related to viral response pathways and interferon signaling by GO Biological Process analysis (Fig. 3I). With leading edge transcripts including *Irf7*, *Oas2*, *Ifit1/2*, & *Mx2*, among others (Figs. 3H-J). These data support and expand upon IHC and flow cytometric findings of microglial activation following phMC activation, suggesting that hippocampal microglia exhibit an interferon-response phenotype that may underlie observed outcomes of enhanced phagocytosis.

### phMC activation leads to a latent increase in regulatory B cells

Beyond IFN-response genes, another top DE transcript by fold change in hippocampal microglia was *Cxcl13* (LogFC=2.13; Figs. 3H & S3E). CXCL13 is a B cell chemoattractant, known to bind the receptor CXCR5 and mediate the recruitment of B cells to both lymphoid follicles and sites of inflammation ^26^. Under neuroinflammatory conditions, such as acute viral infection, microglia increase CXCL13 production in a process that can be regulated by type-I interferons ^27^. Interestingly, we observed a delayed increase in B cells (CD11b-CD45R+CD79α+), compared to myeloid, NK, and T cells, in the peri-hippocampal region following phMC activation (Figs. 4A-B & S1B). This increase in B cells appeared specific to the hippocampus at P12 and was driven by higher numbers of IgM+ cells (Figs. 4C & D). Deep phenotyping of IgM+ B cells revealed an increase in CD1dhi B cells following c48/80 treatment that were also CD27+CD43+CD5+IL-10+ (Fig. 4E), a surface profile aligned with regulatory innate-like B cells (Fig. S3F). Localization of B cells by IHC showed IgM+ B cells near avidin+ phMCs in the velum interpositum (VIP), the leptomeningeal area between the hippocampus and thalamus where MCs are found to be highly enriched ^8^ (Fig. 4F). Finally, ELISA analysis of cerebrospinal fluid (CSF) from rats at the peak of B cell infiltration at P12 revealed an elevated level of IgM in c48/80 treated animals compared to controls (Fig. 4G), supporting not only that IgM+ B cells were increased but also their secretory products.

**Figure 4.**
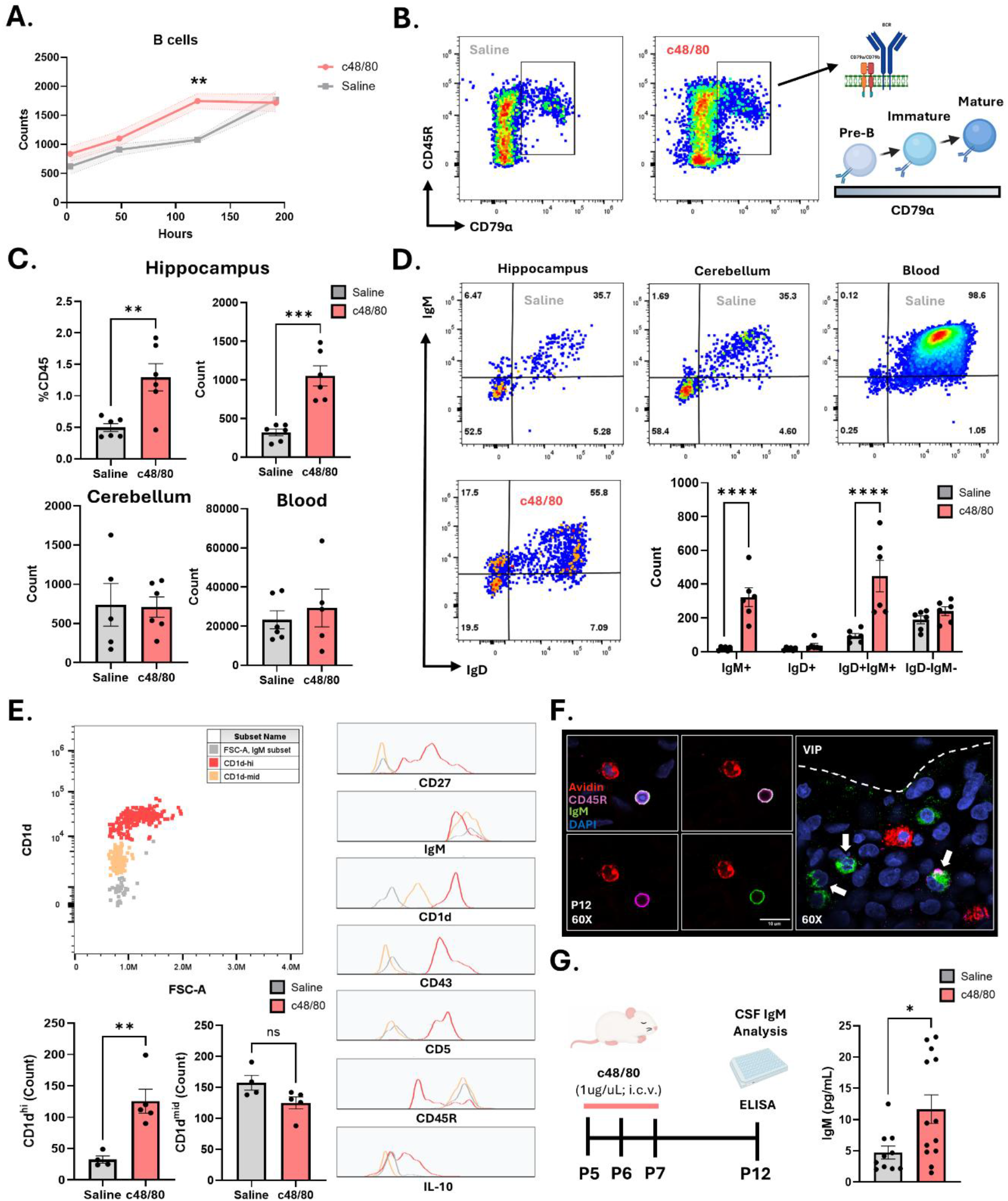
Delayed influx of IgM+ regulatory B cells following phMC activation. **A.** Longitudinal analysis of hippocampal B cell counts from P7+3hrs to P15 plotted by treatment. N=6-7 per treatment (ANOVA; F(3,54)=2.704). **B.** B cell gating strategy for CD45R/CD79α double positive cells. **C.** Analysis of B cell by %CD45 and count between c48/80 treatment and control across the hippocampus, cerebellum, and peripheral blood. N=5-6 per treatment (p<0.05, Student’s t-test). **D.** Representative gating strategy across tissues and treatments for IgM and IgD positivity, pre-gated on CD45R+CD79α+ cells. Bar chart displays B cell counts by treatment in the hippocampus. N=5-6 per treatment (ANOVA; F(3,40)=8.824). **E.** Representative flow plot of CD1d expression binning and subsequent marker profiling. Bar graphs display CD1dhi and CD1dmid counts within the parent gate of IgM+ B cells. Expression profiles of CD1dhi and CD1dmid cells are shown to the right with colors corresponding to those in the flow plot (p<0.05, Student’s t-test). **F.** Representative IHC images of IgM+ B cells (CD45R+) within the VIP at P12 along with phMCs (Avidin+) at 60X magnification. **G.** Schematic for ELISA analysis of IgM within the CSF of c48/80-treated offspring on P12 with bar graph displaying concentration of IgM in pg/mL by treatment. N=10-13 per group (p<0.05, Student’s t-test). Data shown as mean +/- SEM. *=p<0.05. **=p<0.01, ***=p<0.001. ****=p<0.0001.

However, we did not observe evidence of IgM deposition on hippocampal oligodendrocytes at P12, suggesting that this was not a mechanism driving microglial phagocytosis of OPCs. Collectively these results support phMC activation results in a delayed influx in IgM+ regulatory B cells, that may involve CXCL13-mediated recruitment by interferon-stimulated microglia and relate to resolution of inflammation by expression of IL-10.

### phMCs amplify CNS inflammation in response to peripheral poly I:C exposure

Given that our phMC stimulation paradigm involves use of the artificial MC degranulating compound c48/80, we sought to generate a more translationally relevant model of brain MC activation. Considering that phMC activation resulted in the upregulation of interferon-response transcripts in hippocampal microglia and the fact that peripheral viral exposure can result in distinct inflammatory profiles within the CNS ^28^, we developed a model utilizing the viral mimetic poly I:C. MCs are known to express TLR3, the cognate receptor for dsRNA including poly I:C, and respond to stimulation by upregulating production of Type 1 IFNs ^29^. Mining of our bulk RNAseq dataset from sorted MCs revealed that phMCs also express TLR3 at levels comparable to MCs isolated from the skin ^8^ (Fig. S4A). Therefore, we hypothesized that phMCs may act to amplify CNS responses to peripheral inflammation induced by poly I:C. To mimic our c48/80 exposure paradigm and align with data published previously on postnatal poly I:C-induced effects on neurodevelopment ^30^ we exposed rat pups to poly I:C (i.p.) between postnatal days 5-7 and examined immune infiltration and endpoints in line with our previous findings. Flow cytometric analysis of immune infiltrates 3hrs following the final injection of Poly I:C revealed a robust increase in NK cells and classical monocytes similar to that seen with central administration of c48/80 (Fig. S4B).

Additionally, a significant decrease in mOLs was seen at P15 following Poly I:C exposure (Fig. S4C). To test whether the neuroinflammatory consequences of poly I:C involved activation of phMCs, we co-administered the MC stabilizing compound, cromolyn (i.c.v.) with poly I:C (i.p.) and examined whether this affected the numbers of immune infiltrates or oligodendrocyte loss (Fig. 5A). Cromolyn treatment alongside poly I:C resulted in a slight reduction of stimulation-induced NK cell infiltration into the CNS but did not affect the influx of classical monocytes (Fig 5B). It is important to note that cromolyn administration required the use of cryoanesthesia, necessary for i.c.v. injection, which is linked to reduced poly I:C-dependent responses ^31^ and may underlie lower infiltrating immune cell responses compared to poly I:C treatment alone. Interestingly, however, cromolyn treatment appeared to rescue the poly I:C-induced reduction in hippocampal mOLs at P15 (Fig. 5C). Suggesting that poly I:C-induced effects on hippocampal oligodendrocytes are dependent on phMC activation. To examine whether poly I:C exerted direct effects on phMC activation, we evaluated degranulation of phMCs 3.5hrs following peripheral poly I:C exposure using toluidine blue staining. However, we did not observe any differences in MC granulation state following poly I:C treatment (Fig. S4D). The timepoint of 3.5hrs was chosen to allow propagation of signal from the periphery to reach the CNS. We also assessed phMC degranulation 1hr following poly I:C exposure and found no significant differences. Importantly, degranulation is not the only method of release for effector molecules by MCs. Indeed, prior studies support that poly I:C affects the regulation of anti-viral transcripts in MCs, but not degranulation ^29^.

**Figure 5.**
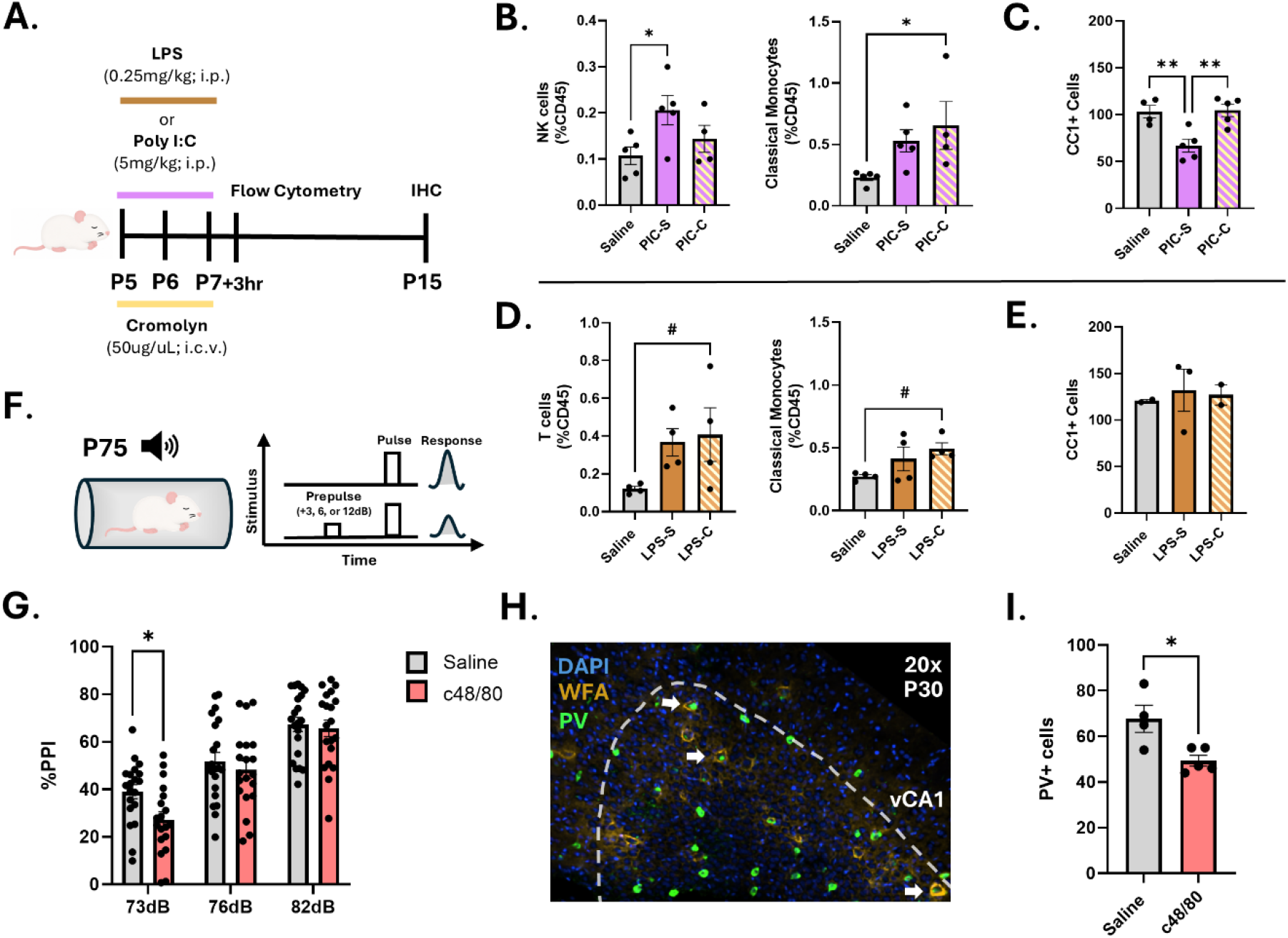
Peripheral poly I:C exposure reduces oligodendrocytes in a MC-dependent manner with effects on schizophrenia-relevant outcomes. **A.** Experimental schematic for peripheral exposures (LPS; 0.25mg/kg, i.p. & poly I:C; 5mg/kg, i.p.) and central administration of the MC stabilizer cromolyn (50ug/uL, i.c.v.). **B & D.** Flow cytometric analysis of infiltrating immune cells following either poly I:C (PIC-S) or LPS (LPS-S) exposure alongside each treatment with cromolyn (PIC-C/LPS-C). Data expressed at %CD45. N=4-5 per group (ANOVA; NK cells (F(2,11)=3.583), T cells (F(2,9)=2.835), Classical Monocytes PIC (F(2,11)=3.867) & LPS (F(2,9)=3.253)). **C & E.** IHC analysis of CC1+ cell number in the hippocampus at P15 across the same conditions. N=2-5 per group (ANOVA; PIC (F(2,11)=10.46), LPS (F(2,4)=0.09642). **F.** Schematic for pre-pulse inhibition (PPI) behavior performed at P75. **G.** Bar graphs showing PPI performance across the decibel (dB) range tested (73dB, 76dB, 82dB) shown by treatment. N=19-21 per treatment (ANOVA; F(2,115)=1.256). **H.** Representative IHC image for parvalbumin (PV) and wisteria floribunda agglutinin (WFA) staining in the ventral hippocampus at P30 shown at 20X magnification. Arrows denote PV+ cells within WFA+ nets. **I.** Bar graph depicting PV+ cell number between c48/80 treated animals and controls (p<0.05, Student’s t-test). Data shown as mean +/- SEM. *=p<0.05, **=p<0.01, #=p<0.1.

We next sought to examine whether phMCs act to amplify CNS responses to other forms of inflammation. Given that phMCs also express other TLRs including TLR4 (Fig. S4E), we repeated the same exposure paradigm using the bacterial cell wall lipoprotein, lipopolysaccharide (LPS). Rat pups exposed to LPS (P5-7) displayed an elevated level of immune infiltrates in the brain which cromolyn was unable to constrain (Fig. 5D). Importantly, unlike poly I:C, LPS did not result in a reduction in hippocampal mOLs at P15 and no change in phenotype was seen in response to cromolyn co-administration (Fig. 5E). Due to a purposely low LPS dosing strategy (0.25mg/kg, i.p.), verification of a CNS response to LPS was performed to ensure model validity. To do this we performed ELISA analysis of IL-6 in the periphery and CNS in response to LPS treatment. This revealed a region- and sex-specific increase in IL-6 in the hippocampus of female animals, but not the cerebellum (Fig S4F & G). We also observed a significant decrease in pup weight at P10 (Fig. S4H) that was not present in poly I:C treated animals (Fig. S4I). Serum IL-6 levels were below detection in P7 pups. These data support that exposure to poly I:C, but not LPS, results in phMC-dependent neuroinflammation including effects on oligodendrocyte development, suggesting that MCs may play an important role in amplifying peripheral inflammation within the CNS under conditions of anti-viral responses.

### Activation of phMCs results in schizophrenia-relevant outcomes

Ultimately, phMC-induced effects on immune infiltrates, microglial phenotype, and oligodendrocytes were developmentally transient. So, we sought to understand whether there were any long-term behavioral changes associated with early life phMC activation. To evaluate this, we treated rat pups using our normal paradigm, c48/80 or saline (i.c.v.) from P5-7, then assessed the animals with a battery of behavioral tests throughout the juvenile and adolescent period (Fig. S5A). We found that phMC activation resulted in a significant reduction in pre-pulse inhibition (PPI) behavior (Figs. 5F & G). This behavioral phenotype appeared highly specific, as we did not observe any effects on locomotion, anxiety, spatial/working memory, or social play behavior following phMC activation (Figs. S5B-E). Importantly, c48/80 treatment did not alter base startle reactivity or habituation within the PPI task (Fig. S5F) nor were any sex x treatment effects observed (Fig. S5G). Interestingly, deficits in PPI behavior have also been documented following neonatal poly I:C exposure ^30, 32^. Evaluation of PPI following peripheral poly I:C treatment (P5-7) revealed similar findings in our hands, with a trending main effect of treatment for a reduction in PPI behavior at P75 following neonatal poly I:C exposure (Fig. S5H), supporting that anti-viral responses and phMC activation may underlie cellular and behavioral phenotypes.

Of importance, PPI is a sensorimotor gating behavior commonly linked to schizophrenia ^33^, relying on coordination across a range of brain areas including brainstem, midbrain, and limbic regions ^34^. Lesion studies suggest that the ventral hippocampus also plays an important role in PPI through local inhibitory tone mediated by parvalbumin-positive interneurons ^35^. For these reasons, we evaluated whether parvalbumin interneurons (PVIs) are affected by neonatal phMC activation. We found that ventral (Figs. 5H & I), but not dorsal (Fig. S5I), PVIs were significantly decreased at P30 in animals treated with c48/80 compared to controls. PVIs are known to be surrounded by perineuronal nets (PNNs), which have also been independently linked to schizophrenia-related symptomology ^36^. Evaluation of PNN density in the ventral hippocampus at P30, by staining with wisteria floribunda agglutinin (WFA), found that WFA volume was highly variable in c48/80 treated animals with several animals showing a dramatic increase in WFA reactivity (Fig. S5J). This phenomenon could represent compensatory PNN formation in response to altered PVI activity, but additional sampling would be needed to confirm. Ultimately, these data link phMC activation to specific deficits in schizophrenia-related behavior that may also involve alterations in PVIs.

## Discussion

Our current study finds that neonatal phMC activation leads to an increase in microglial number and activation state, polarizing microglia toward an interferon-responsive state in the developing hippocampus. This coincides with enhanced microglial phagocytosis of oligodendrocyte lineage cells, particularly OPCs, culminating in a loss of mOLs later in life. Use of simulated-infection models found that peripheral exposure to the viral mimetic poly I:C, but not bacterial-derived LPS, also resulted in a developmental loss of hippocampal oligodendrocytes; a phenotype observed to be dependent on phMC activation. Finally, stimulation of phMCs during early life resulted in specific deficits in PPI behavior that correlate with decreased PVI numbers in ventral hippocampus. Ultimately, these data support that phMCs act to amplify the CNS response to peripheral stimuli in a context-dependent manner and are involved in development of cellular and behavioral outcomes relevant to schizophrenia.

We’ve previously shown that neonatal phMC activation led to an accumulation of IBA1+ cells in the area surrounding the VIP, 3hrs following stimulation. However, we did not detect any measurable changes in hippocampal microglia at this timepoint 8. In the current study, longitudinal characterization of microglia starting at 3hrs following phMC stimulation to more than a week later, revealed that hippocampal microglia number and activation state increased at 48hrs following treatment and resulted in lasting changes in microglial transcriptional profiles, skewing to an interferon-responsive phenotype.

Transcriptomic analyses of microglia across disease-states have identified multiple activation phenotypes including interferon-responsive microglia (IRM), Disease-associated microglia (DAM), and Lipid-droplet accumulating microglia (LDAM) ^37, 38, 39, 40^. IRMs are thought to be highly phagocytic, engulfing and clearing cells and debris during both development and disease ^41^. Recently, IRMs were found to mediate cortical neuron loss following whisker deprivation by phagocytosis of excitatory neurons in mice during the first week of life ^42^, supporting a role for activity dependent phagocytosis of CNS-resident cells by IRMs. In addition to neurons, microglia are known to engage in phagocytic regulation of other CNS-resident cells across the neonatal period including astrocytes ^43^ and oligodendrocytes ^23^. Although, whether these microglial subsets exhibit transcriptional similarity to IRMs, as well as the importance of an interferon-response phenotype in mediating phagocytosis of OPCs in our model remain open questions.

In the CC, developmentally enriched populations of white matter-associated macrophages phagocytose OPCs during the first week of life in rodents to regulate cell number and ensure proper myelination of transcallosal axons ^44^. While myelination in white matter regions happens early, peaking around the 2nd-3rd postnatal week in rodents 9, oligodendrocyte maturation in gray matter is more protracted with limited data on region-specific differences and timing in areas like the hippocampus ^45^. In the current study, mOLs were detected in the CC as early as P9. While, in the hippocampus, appreciable numbers weren’t present until P12, with hippocampal mOL numbers increasing more than 3-fold between P15 and P21. These differences in developmental timing of oligodendrocyte maturation may help explain the restricted effects of phMC activation on hippocampal oligodendrocytes but not those in the overlying white matter. Surprisingly, despite the observed drop in mOL numbers in the hippocampus, no differences were seen in myelin expression by analysis of protein or lipid components. However, it remains possible that ultrastructural alterations to myelin exist such as thickness or axonal wrapping of myelin, outcomes not examined in this study.

Developmental phagocytosis of OPCs by microglia is thought to involve CX3CR1 signaling, as mice deficient for CX3CR1 exhibit reduced engulfment of OPCs and impaired myelin formation at baseline ^44^ as well as in response to insult ^46^. Our bulk RNAseq analysis of sorted hippocampal microglia did not show any change in Cx3cr1 transcripts following c48/80 treatment. However, given that the CX3CR1/CX3CL1 axis is more of a “find me” signal driving microglia chemotaxis, we also examined receptors known to be important for recognition and phagocytosis of cells and debris such as Trem2, Mertk, Axl, among others, but found no treatment-induced alterations to canonical phagocytic receptors on microglia in our dataset. Deeper phenotyping and screening for relevant receptors that may mediate engulfment of OPCs in our model remains an active area of investigation.

Secreted IgM has also been implicated in oligodendrocyte development, with neonatal B-1a-derived IgM shown to bind Fcα/µR on OPCs to enhance proliferation and differentiation ^47^. Regulatory B cells (Bregs) are known to be recruited to the brain under conditions of neuroinflammation in a CXCL13/CXCR5-dependent manner ^26, 48^ and secrete the cytokine IL-10 to restrain local CNS immune responses ^49, 50^. In the current study we show that hippocampal microglia from c48/80-exposed animals exhibit increased expression of Cxcl13 that coincides with B cell infiltration and resolution of broader immune infiltrates at P12. B cells also secrete immunoglobulin, including IgM, which can bind to and enhance clearance of apoptotic cells ^51^. Interestingly, we observed a specific increase in IgM+ B cells and secreted IgM in the CSF of c48/80-exposed animals which may also aid in clearance of apoptotic infiltrating immune cells.

Future efforts could confirm whether B cells are necessary for resolution of inflammation using B-cell depletion methods, such as anti-IgM antibody treatment. Regarding a role for B cell-derived IgM in oligodendrocyte outcomes, we did not observe measurable deposition of IgM within the hippocampus following phMC activation, leading us to believe that IgM is not directly involved in the effects on oligodendrocytes seen in our model.

Peripheral immune activation is known to result in initiation of pro-inflammatory mechanisms that extend to the CNS, where responses can vary greatly due to immune-cell composition, tissue milieu, and specificity of stimuli ^52, 53, 54^. For example, peripheral exposure to the viral mimetic, poly I:C, is known to induce distinct serum and CNS responses with poly I:C treatment increasing circulating type 1 interferons thought to mediate induction of IRMs through brain endothelial cell polarization ^55^, effects absent following LPS. In our model, peripheral poly I:C exposure mimicked the brain immune infiltrate profile and oligodendrocyte-related outcomes seen in response to direct phMC activation using intracranially-delivered c48/80. This effect was abrogated when paired with administration of the MC-stabilizer cromolyn, suggesting that phMC activation may mediate the effects of poly I:C on hippocampal oligodendrocyte loss.

Strong clinical and preclinical evidence links perinatal immune activation to neurological issues later in life, resulting in higher risk ratios for NDDs ^56, 57^, with lasting effects including microglial priming and DNA methylation ^58, 59^. NDDs are primarily diagnosed behaviorally, with alterations commonly observed in sensory, motor, and social domains. While schizophrenia (SCZ) is not officially classified as an NDD under current diagnostic criteria, it is thought to be developmental in origin ^60^ and sensorimotor integration represents a prominent behavioral feature. Patients diagnosed with SCZ exhibit profound deficits in pre-pulse inhibition behavior (PPI) ^61, 62^, findings replicated in animal models of SCZ including conditions involving immune activation ^30, 32^. In the current study we replicate previously published findings of reduced PPI performance following neonatal poly I:C exposure and find that phMC activation results in a similar behavioral phenotype. Moreover, we observed that the number and/or expression of parvalbumin interneurons was decreased in the ventral hippocampus of c48/80-exposed animals compared to controls, a consistent finding observed in clinical and preclinical models of SCZ ^63, 64^.

Importantly, a strong link exists between gestational viral exposure and diagnosis of SCZ later in life, with children born of mothers exposed to influenza during the first trimester having a 7x increased odds ratio of developing SCZ ^65^. It could be possible that CNS-resident MCs act to amplify anti-viral responses in the developing human brain as well. We have previously found evidence of phMCs in post-mortem human tissue as early as 8-days-old 8. If we overlay the timeline of phMC residency in rats onto the comparative developmental epoch in humans, it would span from the 3rd trimester until the first days of life ^66^. Suggesting that phMCs may exist even early in the developing human brain than we’ve detected to date, with potential implications for their role in perinatal inflammatory conditions clinically, including schizophrenia.

Limitations of this work include limited experimental scope for regional brain outcomes, focusing mainly on the hippocampus and related areas. It is possible that effects of phMC activation extend to other brain areas or tissues that were not considered in this study. Additionally, while many of the experimental outcomes are interrelated, mechanistic studies are needed to confirm cause and effect between phMC activation, microglial responses, and oligodendrocyte outcomes.

Ultimately, we find that neonatal phMCs amplify anti-viral responses in the CNS, with implications for new adjunctive therapies leveraging stabilization of MCs for remediation of early life viral inflammation induced neurological outcomes.

## Acknowledgements

We thank University of Maryland School of Medicine (UMSOM) Confocal Microscopy Core and UMGCCC Flow Cytometry Core. Nanostring sequencing data were generated by the Maryland Genomics core of the Institute for Genome Sciences at UMSOM, with bulk RNAseq performed by Plasmidsaurus. Research was supported by grants from NIAID (T32AI095190; M.R.B.) and NIMH (R01MH052716-26; M.M.M).

## Materials and methods

### Animals

Adult Sprague-Dawley rats, obtained originally from Charles River Laboratories and subsequently bred in-house, were maintained on a 12:12h reverse light/dark cycle. Animals were housed in 20cm × 40cm × 20cm deep cages with corncob bedding and ad libitum food and water. Prior to breeding, adult female animals were group housed with other females and males were singly housed with wood blocks for enrichment. Female rats paired for mating were vaginally lavaged daily until they became sperm positive, which was deemed E0 and the day of birth deemed postnatal day 0 (PN0). Males and female pups were included equally across all treatment groups. Sex as a biological variable was considered across all experimental outcomes and only in instances where no clear sex effect was detected were data then combined for analysis. All experiments were conducted with approval from the Institutional Animal Care and Use Committee of the University of Maryland School of Medicine.

### *In vivo* injections

Bilateral 1uL intracerebroventricular (i.c.v.) injections were performed between P5-7 on cryoanesthetized pups using a 23-G Hamilton syringe attached to a stereotactic instrument placed 1mm lateral to the midline, 1mm anterior to bregma, and 3mm into the brain. The drugs injected were all diluted in sterile saline and include compound 48/80 (c48/80) (1μg/μL, 2uL total; Sigma Cat#2313), cromolyn (50ug/uL; Sigma, Cat#C0399), or a saline control. Pups were returned to normal body temperature under a heat lamp for at least 10 minutes before being returned to the dam. Intraperitoneal (i.p.) injections of LPS (0.25mg/kg; ThermoFisher, Cat#L23351), poly I:C (5mg/kg; MilliporeSigma, Cat#P9582), anti-CD49d (5ug/g; Biolegend, Cat#200103), Mouse IgG2ak Isotype Control (5ug/g; BD, Cat#553454), or saline were brought up to 100uL in sterile saline and administered to unanesthetized pups. In the case of LPS & poly I:C (i.p.) used in conjunction with cromolyn (i.c.v.), i.p. injections were performed 1hr prior to cryoanesthesia and subsequent i.c.v. injection to facilitate appropriate systemic responses. Injection of anti-CD49d antibody or isotype control (i.p.) was performed 18hrs prior to c48/80 exposure (i.c.v.) to allow for appropriate serum levels before treatment.

### Flow Cytometry

Brain tissue was collected and processed for flow cytometry from pups ranging from P7-P15. Tissue dissociation and cell staining was performed as previously described ^8^. Briefly, hippocampal or cerebellar tissue was microdissected from brain tissue of rat pups transcardially perfused with ice-cold 1X PBS and submerged in an enzyme mix of 0.1 mg/mL collagenase-D (Sigma Cat#11088866001) and 0.25 mg/mL DNase I (Sigma Cat#10104159001) and placed in a 37°C water bath for 30 minutes with constant trituration. Samples were washed with RPMI, strained through a 70μM filter, and centrifuged at 1500 g × 3 min. Pelleted cells were resuspended in a 37% Percoll (Sigma) solution and centrifuged at 1200 g × 10 minutes with no brake. After removal of the top band of myelin debris, cells were washed with FACS buffer (2% FBS with 2mM EDTA in PBS). All samples were resuspended in a blocking solution (1:100 anti-CD32, BD Biosciences Cat#500273) for 10 minutes prior to the addition of a 2x staining antibody cocktail in FACS buffer for 20 minutes. After washing, cells were labeled with streptavidin tags in FACS buffer for 20 minutes. Cells were washed and flow cytometry was performed on a Cytek Aurora five-laser flow cytometer, courtesy of the University of Maryland School of Medicine’s & Greenebaum Comprehensive Cancer Center’s Flow Cytometry Core. Data were analyzed using FlowJo (BD) and gates were set on a fluorescence minus one (FMO) control.

### Longitudinal Immune Panel

For characterization of immune infiltrates between P7-P15, the following panel was used: CD45-AF700 (1:200; Biolegend, Cat#202218), CD11b-V450 (1:75; BD Cat#562108), CD3-BV605 (1:200; BD, Cat#563949), CD43-FITC (1:200; BioRad, Cat#MCA54FT), CD45R-PE-Cy7 (1:700; Invitrogen, Cat#25-0460-82), CD161-APC (1:1000; Biolegend, Cat#20506), CD79α-PE (1:200; Invitrogen, Cat#12-0792-41), FcER1α-BV786 (1:400; BD, Cat#744625), HIS48-Biotin (1:400; Invitrogen, Cat#13-0570-82), Streptavidin-PE-Dazzle594 (1:500; Biolegend, Cat#405247), Live/Dead-ef780 (1:4000; ThermoFisher, Cat#65-0865-14). Flow cytometry was performed as described above with the addition of secondary and intracellular staining. Secondary staining for 15mins was performed for HIS48-Biotin using conjugated streptavidin. Samples were then washed in 1X permeabilization buffer (ThermoFisher, Cat#00-8333-56) and incubated with CD79α for 15mins for intracellular labeling of the Ig receptor. Samples were washed again in 1X permeabilization buffer, followed by 1X FACS, then transferred to 5mL tubes for flow cytometric analysis.

Compensated and cleaned flow cytometric data (Flow AI; FlowJo) from the P7+3hr time point was downsampled to 100k cells per animal (Downsample; FlowJo) and concatenated by treatment group. Data were then clustered and mapped using custom R scripts. Briefly, following arcsinh transformation and percentile normalization, UMAPs were generated using the UMAP plugin with clustering performed using FlowSOM (FlowJo) followed by implementation of the Bioconductor package “ConsensusClusterPlus” using k=15. Meta-clusters were merged and annotated based on marker expression.

### B-cell Panel

Deep phenotyping of B cells by flow cytometry was performed using the following panel: CD45-AF700 (1:200; Biolegend, Cat#202218), CD79α-PE (1:200; Invitrogen, 12-0792-41), CD45R-PE-Cy7 (1:700; Invitrogen, 25-0460-82), CD5-BB700 (1:200; BD, 746221), IgM-BV510 (1:200; BD, 742500), CD43-FITC (1:200; BioRad, Cat#MCA54FT), IL-10-AF647 (1:100; Biolegend, Cat#562156), CD1d-BV605 (1:100; BD, Cat#745086), CD27-BV421 (1:100; Biolegend, Cat#124223), Live/Dead-ef780 (1:4000; ThermoFisher, Cat#65-0865-14). Flow cytometry was performed alongside intracellular staining for IL-10 and CD79α as described in the longitudinal immune panel.

### Microglial FEAST

Quantification of microglial phagocytosis by flow cytometry was performed using the “FEAST on cells harvested from perfusion fixed tissue” protocol described by Dissing-Olesen et al, 2023 ^25^ with the following modifications: no acid wash. Briefly, rats were transcardially perfused with 1X PBS followed by 4% PFA using methods as described in the “Histology” section. Hippocampi (comprising both dorsal and ventral portions) were dissected from each animal and minced in PFA quenching solution. Tissue was then digested in a pre-heated collagenase D (5mg/mL) solution for 1hr, triturated and filtered using a 70µm nylon filter. Cells and debris were separated using 25% BSA, spinning at 1200 x g for 10mins with no brake. Then cells were washed and moved to a 96-well v-bottom non-adherent plate for blocking, additional fixation, and staining according to the published procedures. Antibodies used for flow characterization: CD45-AF700 (1:200; Biolegend, Cat#202218), CD11b-FITC (1:200; BD Cat#554982), PDGFRa-BV421 (1:50; BD, Cat#568239), CD68-PE-Cy7 (1:200; ThermoFisher, Cat#25-0689-41), BST2-PE-Dazzle594 (1:100; ThermoFisher, Cat#BST2-11-BIOTIN), MBP-AF647 (1:100; Biolegend, Cat#850909), Live/Dead-ef780 (1:4000; ThermoFisher, Cat#65-0865-14).

### Histology

Brain tissue was collected from terminally anesthetized rats using transcardial perfusion of fixative followed by tissue sectioning and staining. Briefly, rats were injected with 0.05-0.1mL Fatal-Plus (Cat #), adjusted for weight and age, monitored until unresponsive to toe-pinch, then transcardially perfused with 4% PFA in 1X PBS (pH 6.8-7.2). Following extraction, brains were transferred to glass scintillation vials and post-fixed for 1hr at RT in 4% PFA before being transferred to 30% sucrose and stored at 4dC long-term until sectioning. Tissue sectioning was performed using a freezing cryostat (Leica) at thicknesses ranging from 25-45µm, depending on outcome measures. Sections were direct-mounted onto Superfrost slides (VWR, Cat#48311-703), allowed to sit out overnight to dry, then transferred to −80dC for long-term storage.

### Immunofluorescence

Antibody-based analysis of protein expression was conducted by immunolabeling against the following proteins, listed with their respective experimental concentrations and in order of appearance in the manuscript: (IBA1 (1:500; Cat #), CD68 (1:500; Cat #), BCAS1 (1:500; Cat #), PDGFRα (1:250; Cat #) CC1 (1:250; Cat #), ASPA (1:250; Cat #), MBP (1:500; Cat #), SOX10 (1:500; Cat #), CD45R (1:200; Cat #), IgM (1:500; Cat #), DAPI (1:4000; Cat #), WFA (1:500; Cat #), PV (1:500; Cat #)). All primary antibodies were detected using indirect immunofluorescence using AlexaFluor donkey anti-species secondary antibody conjugates across the following wavelengths (488nm, 555nm, 568nm, 647nm). Secondary antibodies were all used at 1:500 dilution.

Immunolabeling was performed using the following methods. Tissue slides were retrieved from the freezer and left to thaw at RT for ∼20mins. Slides were then placed into mailers that were filled with either 1X PBS or Sodium Citrate antigen retrieval (AR) solution (formula). In the case of AR, slide mailers were heated for 20mins at 90dC in a steamer then removed and allowed to return to RT before proceeding with immunolabeling. The only antibody that was not used in conjunction with AR was PDGFRα due to loss of signal post-AR. Following rehydration in 1X PBS, slides were removed from mailers, tissue was encircled using a hydrophobic pen, and slides were placed into a humidified chamber. First a blocking solution of 2.5% BSA in 0.4% PBS-Triton X (PBST) was pipetted onto tissue (500uL/slide) and allowed to incubate for 30mins at RT. Then blocking solution was removed and the primary antibody cocktail was added at respective dilutions in 0.1% PBST. Tissue was incubated with primary antibody solution overnight at 4dC. Following primary, slides were returned to mailers, washed 3x with 1X PBS and then incubated with secondary antibody solution in 0.1% PBST. Samples were left to incubate with secondary for 1hr at RT, then washed a final three rounds before counter-stained with DAPI for 10mins before cover slipping using FluorSave (Sigma, Cat#345789) mounting solutions and 1.5H glass coverslips.

Image acquisition of immunolabeled tissue was conducted using a Nikon CSU-W1 spinning disk confocal microscope available through the UMB Confocal Microscope Facility, equipped with 405, 488, 561, and 647 lasers, using a 20x (0.75 NA) or 60x (1.49 NA) TIRF oil-immersion objectives using Nikon Elements software. Imaris software (Bitplane) was used for image analysis and 3D reconstructions. Final IHC data represent averaging between 1-3 slices per animal, with 1 slice per slide selected for analysis.

### Toluidine Blue Staining

Visualization of mast cell degranulation was performed by staining tissue slices with a 0.1% Toluidine Blue (Tblue) solution (Sigma, Cat#198161). First, a 1% Tblue solution was made in 70% ethanol (EtOH) that was then diluted 10x in 1% NaCl for a working concentration. Tissue slides were removed from the freezer, allowed to thaw at room temperature, then processed sequentially through the following staining protocol by submersion: 2mins 60% EtOH, 2mins 0.1% TBlue solution, 15sec 50% EtOH, 45sec 70% EtOH, 2mins 95% EtOH, 2mins 100% EtOH. Finally, slides were submerged in Xylen to remove excess alcohol and coverslipped using DPX mounting media (Sigma, Cat#06522). Once dry, slides were imaged on a Keyence BZ-X700 microscope using a 40x (0.95 NA) objective and BZ-X Viewer software. Degranulation state of mast cells was determined using an AI-assisted cell segmentation platform, Biodock (biodock.ai) using a 5-level degranulation scale with 5 being the most degranulated and 1 being the least. Model training involved labeling of 1,192 cells across 24 images. Cell counts across degranulation states were exported from Biodock and analyzed in Excel. Analysis was performed using Chi-squared testing.

### NanoString

NanoString was performed for transcriptomic analysis of bulk hippocampal tissue on P9. Briefly stated, hippocampi dissections were collected from P9 rat pups following exposure to either c48/80 or saline i.c.v. from P5-7. Following extraction, tissue was flash frozen in 2-methylbutane on dry ice and stored at −80dC until use. For RNA extraction, hippocampi were thawed in 1mL Qiazol lysis reagent (Qiagen, Cat#79306) on ice for 30mins. Then tissue lysis was performed using a Bullet Blender tissue homogenizer (Stellar Scientific, Cat# NA-BT12LT) until solution was homogeneous. For phase separation of RNA, 200uL of 4-bromoanisole was added to each tube and samples were shaken vigorously, then spun at 12k x g for 15mins at 4dC. Supernatant from these preparations was added to 475uL Ethanol and then samples were loaded into RNeasy mini spin columns (Qiagen, Cat#74106), washed and treated with DNAse then eluted. RNA concentration was confirmed using Nanodrop. Transcriptomic analysis was performed using the NanoString nCounter Analysis System (UMB Institute for Genome Sciences). Subsequent data were normalized using NanoString nCounter software and analyzed in R using the NanoTube package.

### ELISA

Analysis of MBP and IgM in the CNS of rat pups was performed according to manufacturer instructions using a commercially available ELISA assay (MBP: LSBio, Cat#LS-F4093-1; IgM: ThermoFisher, Cat#88-50540). For analysis of MBP, brains were extracted from rats perfused with 1X PBS, then hippocampi were dissected on ice and lysed in 1X RIPA buffer supplemented with protease inhibitors. Tissue was then disrupted using a handheld sonicator and samples diluted 10x then added to the 96-well plate with procedures performed as outlined in the product manual. For IgM, CSF was extracted from P12 pups at the foramen magnum at the base of the skull and stored at −80dC until use. Samples were run, undiluted, following manufacturer instructions. Plates were read at 450nm on a Tecan plate reader.

### Lipidomics & Metabolomics

Hippocampal tissues were homogenized by sonication (Branson SFX150, amplitude 25%, 50% duty cycle, 20 seconds) in 500 μL of 50% cold methanol. Homogenates were centrifuged at 16,000 × g for 10 minutes at 4 °C. Lipids and polar metabolites were simultaneously extracted from the same samples via two phase extraction. Phase separation was performed by adding one-third volume of chloroform, followed by centrifugation at 16,000 × g for 10 minutes at 4 °C. The bottom phase, containing lipids, was collected into a glass vial and the upper phase containing polar metabolites was collected in an Eppendorf tube. Samples were dried using a Genevac EZ-2 SpeedVac in HPLC and aqueous mode for lipids and polar metabolites, respectively, for approximately 1h. Samples were stored at −20°C until the day of analysis. Prior to mass spec run lipid samples were resuspended in 30 μl 2:1:1 (v/v) 2-propanol:acetonitrile:water and metabolites in 90% acetonitrile. Lipids were chromatographically separated using an Agilent 1290 Infinity II UHPLC system equipped with a Zorbax Eclipse Plus C18 column (100 × 2 mm, 1.8 μm particle size; Agilent), coupled to a timsTOF Pro 2 mass spectrometer (Bruker). The mobile phases consisted of solvent A (10 mM ammonium formate in acetonitrile/water, 60:40, v/v) and solvent B (10 mM ammonium formate in 2-propanol/acetonitrile, 90:10, v/v). The gradient profile was: 30% B at 0 min (0.2 mL/min), maintained at 30% B at 0.5 min (0.25 mL/min) and 1.2 min (0.4 mL/min), followed by a gradual increase to 68% B at 5.2 min and 75% B at 21.2 min. The proportion of solvent B was subsequently increased to 97% at 21.7 min and maintained until 26.0 min, before returning to the initial conditions (30% B) at 26.5 min.

The total run time was 28 min. The column and autosampler temperatures were maintained at 60 °C and 4 °C, respectively, and the injection volume was 3 μL for each mode. Untargeted lipid annotation was performed using MetaboScape software (Bruker), which internally contains ms/ms spectra for lipid identification. Polar metabolites were chromatographically separated using an Agilent 1290 Infinity II UHPLC system using a Waters Atlantis Premier BEH Z-HILIC VanGuard Fit (100 × 2.1 mm, 1.7 μm particle size) coupled to a timsTOF Pro 2 mass spectrometer (Bruker). Mobile phase A was 20 mM ammonium carbonate, 5 μM medronic acid in water. Mobile phase B was 10% mobile phase A + 90% acetonitrile. The gradient profile was: 0 min, 95% B, 0.18 ml/min; 14 min, 55% B, 0.18 ml/min; 15 min, 20% B, 0.18 ml/min; 19 min, 20% B, 0.18 ml/min; 19.50 min, 95% B, 0.18 ml/min; 22 min, 95% B, 0.18 ml/min; 25 min, 95% B, 0.4 ml/min; stop time, 29 min. Column temperature was 40 °C and autosampler temperature was 4 °C and the injection volume was 3 μl. Metabolite peak areas were identified using TASQ software (Bruker).

### Bulk RNAseq

Neonatal rats treated i.c.v. with c48/80 or saline between the ages of P5-7 were euthanzed on P12. Brains were extracted and the peri-hippocampal region was dissected out and processed for flow cytometry using methods outlined previously (see “Flow Cytometry” section). A simplified flow panel was used for FACS-isolation of microglial (CD45intCD11b+) from hippocampal preparations, which included the following antibodies: CD45-AF700 (1:200; Biolegend, Cat#202218), CD11b-FITC (1:200; BD Cat#554982), Live/Dead-ef780 (1:4000; ThermoFisher, Cat#65-0865-14). Microglia were sorted using an Aurora CS (University of Maryland School of Medicine’s & Greenebaum Comprehensive Cancer Center’s Flow Cytometry Core) with an average sort yield of 100-150k microglia per hippocampal dissection. Cells were sorted into 1X FACS buffer in 5mL tubes, spun-down briefly, then resuspended in 50uL DNA/RNA Shield (Zymo Research, Cat#R1100-50) in PCR tubes. Microglia were pooled across two animals for each sample to achieve appropriate yield for Bulk RNAseq analysis. Samples were sent to Plasmidsaurus for RNA extraction and sequencing. Differential expression data were prepared by Plasmidsaurus and analyzed using R for visualization. Pathway enrichment was performed using the browser-based tool Enrichr (Maayan Lab).

### Behavioral Studies

Neonatal rats treated i.c.v. with c48/80 or saline between the ages of P5-7 were subjected to behavioral testing across the juvenile and young adult period (P28-P75). Across all behaviors, animals were acclimated to the testing room for at least 1hr before testing. Top-down recording using a USB camera (DMK 22AUC03) was used for Open-Field, Y-Maze, and SOR. Social play was recorded using a single infrared camera (FLIR Blackfly S BFS-U3-23S3C) at a side-view to the arena. Intervals between each behavioral task were at least 24hrs. Arenas were cleaned with 70% ethanol between each animal. Assays used for behavioral characterization and relevant details listed below.

### Open-Field

For testing of locomotion behavior and anxiety, open-field was performed on rats at P28 using the following criteria. Rats were placed in a 50.8×38.1×25.4cm arena with opaque walls and allowed to freely explore the empty arena for a period of 10mins. Data analyzed using AnyMaze. Output measures included time spent in center vs. surround and total movement.

### Y-Maze

Spontaneous alteration in the Y-maze was used to assess non-spatial cognitive performance. On P29, rats were placed in one arm of a 3-arm maze (arm length – 60.96×11.43×25.4cm) and allowed to freely move through the maze across a period of 8mins. Data analyzed using AnyMaze. Output measures included the percentage of spontaneous alterations.

### Social Play

To assess social play behavior, animals had two consecutive 10min “play dates” across two days. Each animal was paired with a treatment, sex, and age (within 3 days) matched non-cage-mate conspecific. On P31 animals were marked with inedible marker for identification, and then each pair was placed in a clear plexiglass arena (52×31.75×30.5cm) with TEK Fresh bedding to acclimate for at least 2 minutes. Animals were then videotaped for 10min and upon completion, were returned to their home cages. This was then repeated on P32 with animals playing with their same partner. Videos were scored by a researcher using BORIS behavioral analysis software ^67^, blinded to treatment, to quantify *pouncing*, *pinning*, and *boxing*. Average play across both days was calculated for each animal.

### Spatial Object Recognition

To test spatial memory, animals were subjected to the spatial object recognition (SOR) task on P35. In this task, animals are trained with a specific spatial orientation within the arena, the animals are removed and one object changes location, then the animals are reintroduced at a fixed time interval and interaction with both objects is quantified. For this version of the assay, two objects were used of different shapes (cylinder & cone) and placed on the same lateral plane. Performance of the assay including a 5min habituation phase to the empty arena, then two subsequent 5min trials with both objects on the same side of the arena. Between each trial, the animal was removed and the arena cleaned with 70% ethanol. After a 24hr period following the last trial, animals were re-introduced to the area with one object moved diagonally across the arena and retention of spatial memory was analyzed using a time discrimination index ((moved-unmoved)/sum). Data scored manually by blinded experimenter. Time spent interacting with each object was recorded using BORIS behavioral analysis software (Friard & Gamba, 2016).

### PPI

Pre-pulse inhibition (PPI) behavior was performed at P75 by placing one animal at a time into a large animal enclosure device (SD instruments) atop a piezoelectric tabletop within an ABS isolation cabinet (SR-Lab, SD instruments). Rats were then exposed to a series of acoustic trials according to the following protocol: 1) 5 minute acclimation period for background recording, 2) 5x pulse-alone (120dB), 3) 10x pulse-alone (120dB), 10x each prepulse+pulse (3 intensities - 3, 6, & 12 dB above a background of 70dB), and 10x no stim (background noise only). Acoustic stimuli during this step were performed in pseudorandom order. 4) 5 x pulse-alone (120dB). Auditory stimuli were presented for 40msec, with behavioral responses recording during a 250msec window immediately following stimulus. Intertrial interval was an average of 15sec. Following testing, animals were euthanized and brains were collected for long-term endpoints. Outcome measures of interest included baseline startle response (10x pulse alone during step 3), startle habituation (startle response from step 2 –startle response from step 4)/ startle response from step 2)*100), and %PPI (from step 3 ((120dB-prepulse+pulse at given intensity)/120dB)*100). Averaged Vmax values were used for all calculations. SR-Lab software was used for data acquisition and export.

### Statistical Analysis

Statistical comparisons between groups were conducted using testing strategies appropriate for data type. For longitudinal analysis of immune cell infiltrates, “omics” data, behavior, and B cell isotype analysis a two-way ANOVA was used to compare treatment x time or treatment by cell type/analyte interactions. For “omics” experiments false discovery ratio (FDR) correction was used, but comparisons within experiments often did not pass at an FDR<0.05. Therefore, outcomes are considered exploratory in nature until corroborated. Experiments involving peripheral immune activation or blockade, analyses were conducted using a one-way ANOVA. All other testing was performed using Student’s t test. Each outcome measure was screened for an effect of sex and data were collapsed by sex if absent.

---

**Figure S1.**
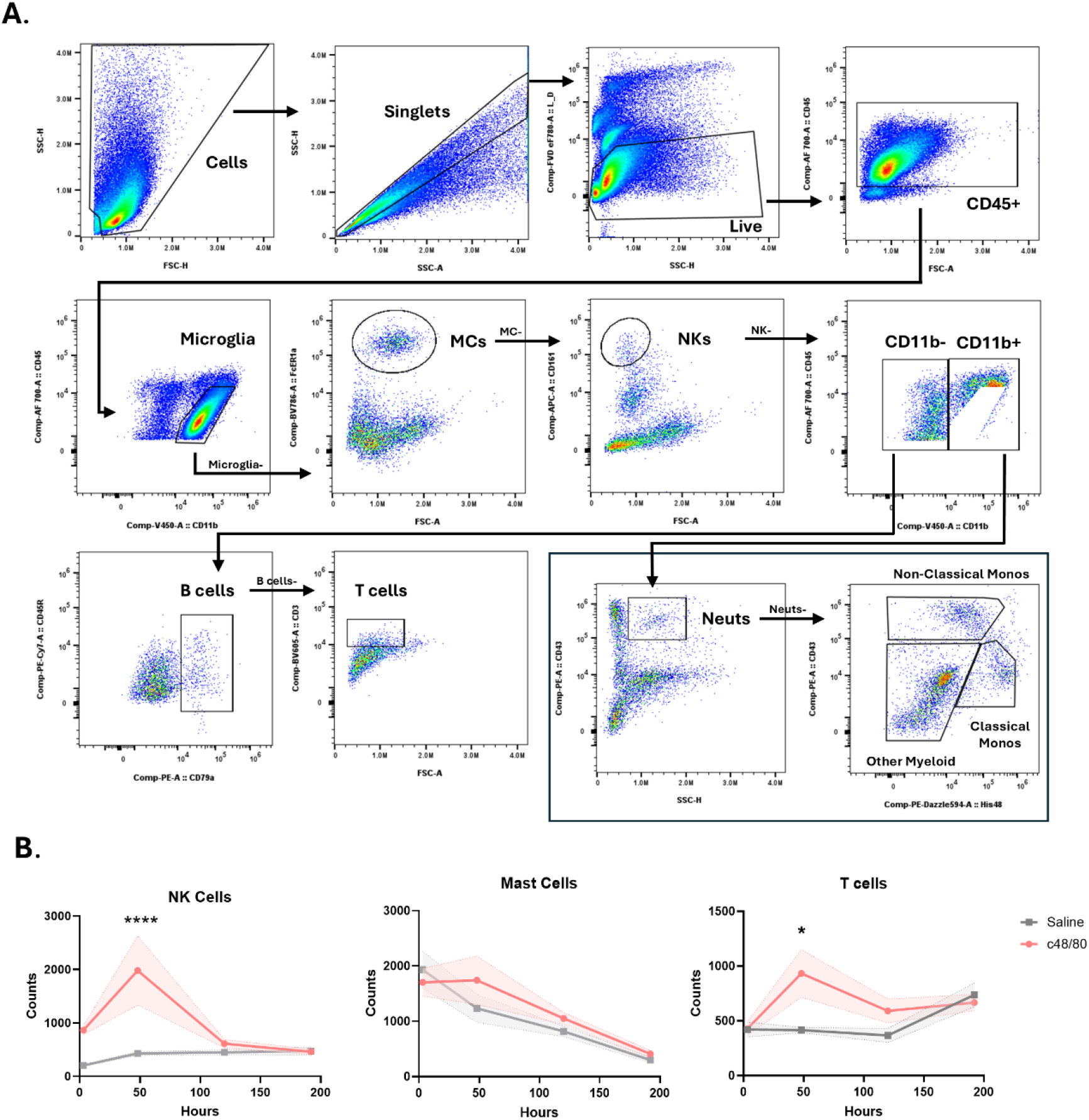
Gating strategy for longitudinal brain immune characterization including additional cell types. **A.** Representative gating strategy for brain immune cells. **B.** Longitudinal characterization of NKs (CD161hi), mast cells (FcER1αhi), and T cells (CD3+) from P7+3hrs to P15 in the hippocampus of c48/80 treated or saline control animals. N=6-7 per treatment (ANOVA; NK Cells (F(3,53)=4.650), Mast Cells (F(3,53)=0.8453), T cells (F(3,54)=2.463). Data shown as mean +/- SEM. *=p<0.05, ****=p<0.0001.

**Figure S2.**
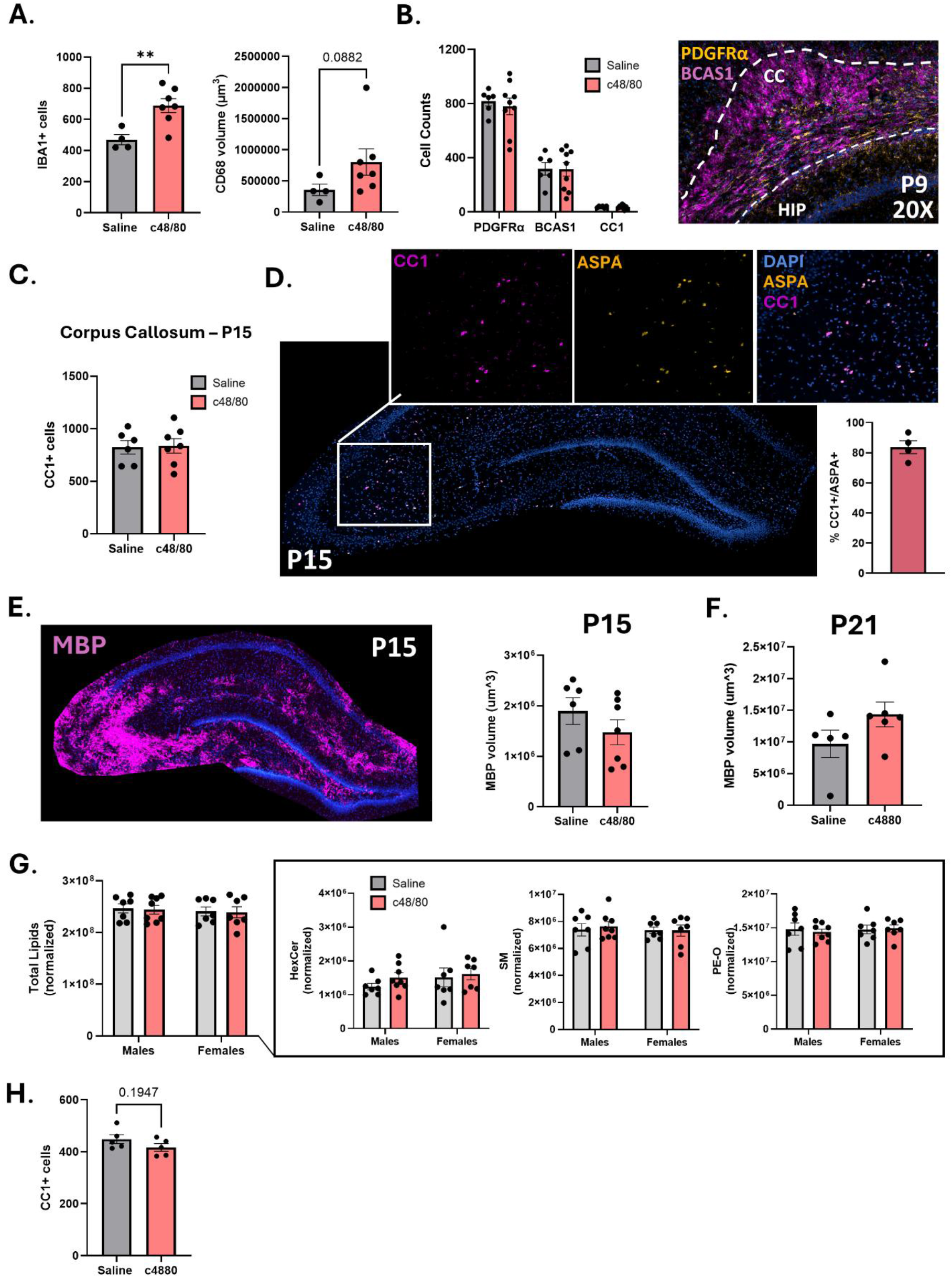
Additional characterization of microglia and oligodendrocyte outcomes by region and time. **A.** IHC analysis of IBA1+ cells and CD68 volume in the CC by treatment. N=4-7 per group (p<0.05, Student’s t-test) **B.** IHC quantification of oligodendrocyte lineage cells in the CC at P9 between treatment and control and representative IHC image for PDGFRα and BCAS1 staining at 20X magnification. CC=corpus callosum, HIP=hippocampus. N=6-9 per group. **C.** IHC analysis of CC1+ cells in the CC at P15 between treatment and control. N=6-7 per group. **D.** Representative IHC image of dual immunolabeling for CC1 and ASPA at P15 to confirm mature oligodendrocyte identity, with inset bar graph displaying the percentage of cells that were CC1/ASPA double-positive. N=4. **E.** Representative IHC image of myelin basic protein (MBP) staining in the hippocampus at P15 and quantification of MBP volume by treatment. N=6-7 per group. **F.** Quantification of MBP volume at P21 between treatment and control animals. N=5-6 per group. **G.** Bar graph showing total normalized lipid values and a subset of selected myelin-enriched lipids split by treatment and sex. N=7-8 per group. **H.** Number of hippocampal CC1+ cells by treatment at P21. N=5 per group (p<0.05, Student’s t-test). Data shown as mean +/- SEM. **=p<0.01.

**Figure S3.**
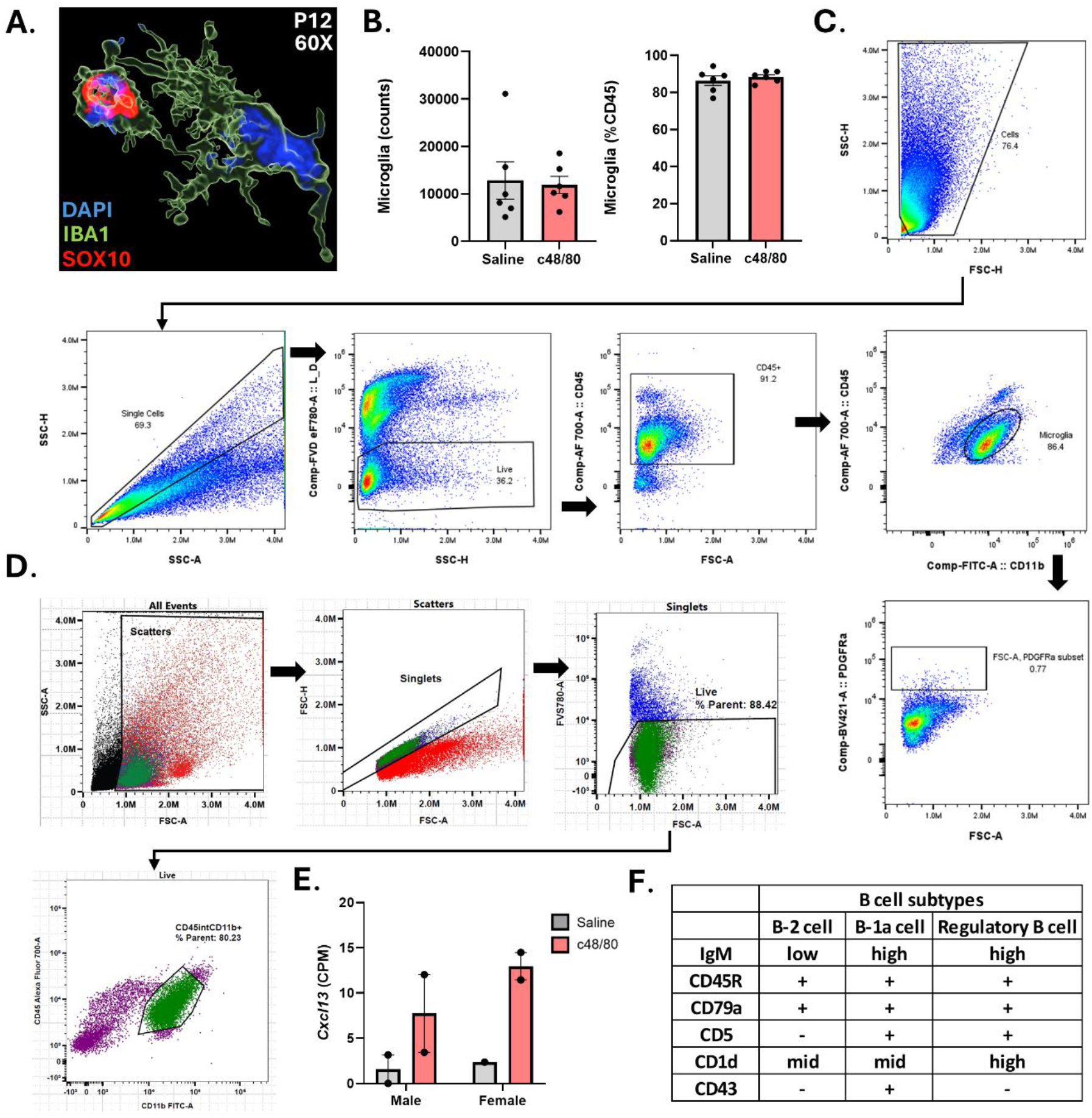
Characterization of microglial phagocytosis of oligodendrocytes. **A.** Representative IHC image showing a SOX10+ cell inside of a microglial phagocytic cup from a c48/80 treated animal at P12. 60X magnification and IMARIS 3D reconstruction. **B.** Flow cytometric data from FEAST experiments displayed in bar graphs for count and %CD45 for hippocampal microglia (CD45intCD11b+) by treatment condition. N=6 per group. **C.** Representative flow gating strategy for %PDGFRα+ microglia in FEAST assay. **D.** Representative gating strategy for FACS-isolation of microglia from the hippocampus. Performed on an Aurora CS. **E.** Bar graph displaying counts per million (CPM) data for *Cxcl13* expression from microglial bulk RNAseq dataset shown by sex and treatment. Data shown as mean +/- SEM. N=1-2 per group. **F.** Table displaying selected B cell subtypes stratifying by B2/B1/Breg marker profiles. Plus sign denotes presence, minus sign absence of a given marker. Low/mid/high represent ranges of expression intensity for relevant markers.

**Figure S4.**
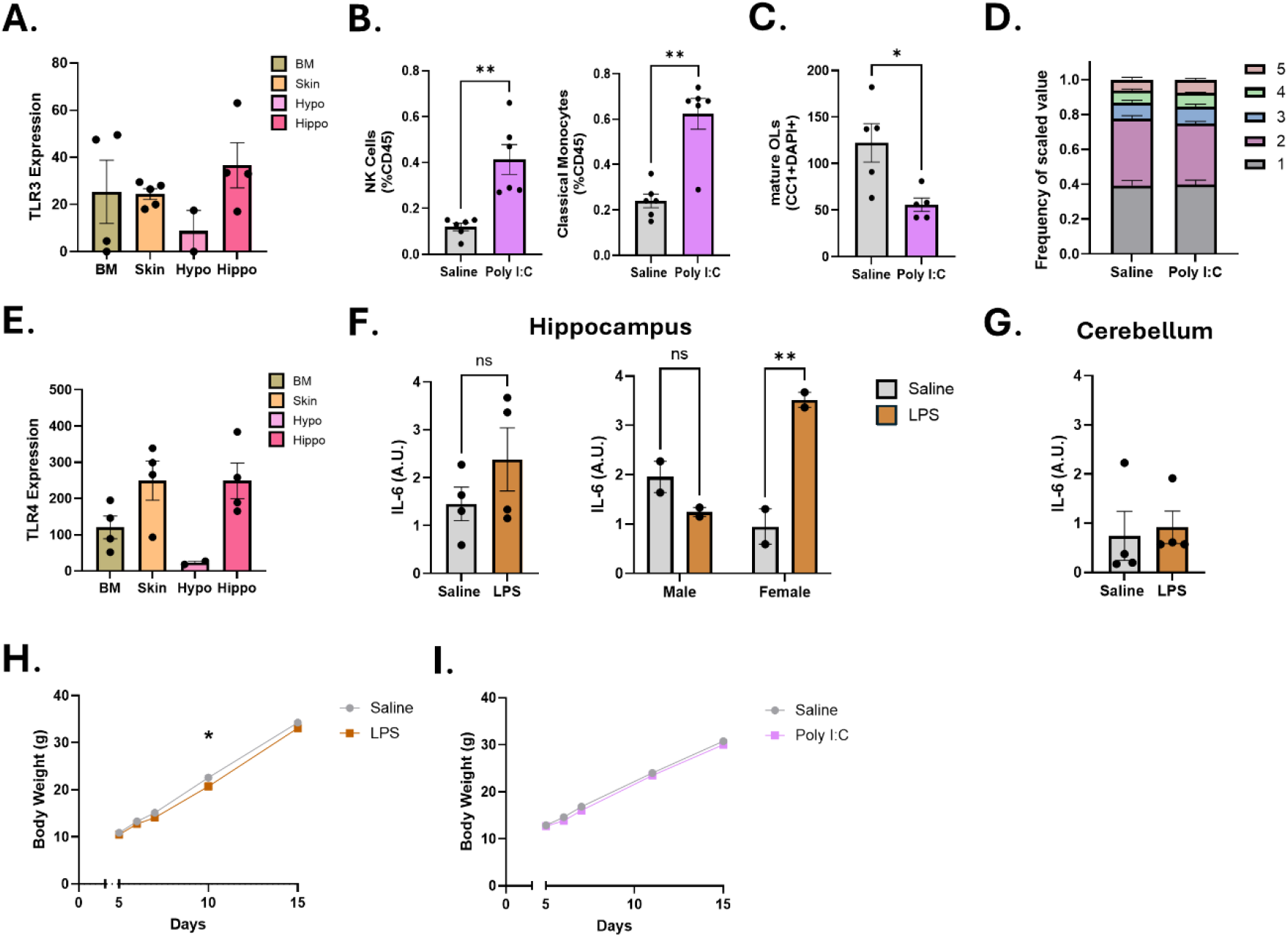
CNS inflammation following peripheral poly I:C or LPS exposure. **A.** Expression of TLR3 from bulk RNAseq analysis of FACS-isolated MCs represented in counts per million (CPM) across sites of origin. BM=bone marrow, Skin, Hypo=hypothalamus, Hippo=hippocampus. **B.** Flow cytometric analysis of hippocampal immune cell infiltrates following peripheral poly I:C exposure (5mg/kg, i.p.). N=6 per group. **C.** IHC analysis of CC1+ cells in the hippocampus shown by treatment. N=5 per group (p<0.05, Student’s t-test). **D.** Stacked bar chart analysis of mast cell degranulation at 3.5hrs following peripheral poly I:C treatment. Degranulation quantified on a 1 to 5 scale with 1 being fully granulated and 5 being fully degranulated. Data were analyzed using chi-squared testing. N=5-6 per group. **E.** Expression of TLR4 from bulk RNAseq analysis of FACS-isolated MCs represented in counts per million (CPM) across sites of origin. BM=bone marrow, Skin, Hypo=hypothalamus, Hippo=hippocampus. **F.** ELISA analysis of IL-6 levels from hippocampal lysates at 3hrs following the final exposure of LPS (P7+3hrs time point). Data shown between treatment conditions collapsed by sex (N=4 per group) as well as sex stratified (N=2 per group) (ANOVA; F(1,4)=41.37). **G.** ELISA analysis of IL-6 levels from cerebellar lysates in the same animals as Figure S4F. **H & I.** Longitudinal body weight tracking for pups from P5-P15 exposed to LPS (H) or poly I:C (I) i.p.. N=3-7 per group (ANOVA; F(4,25)=0.9276). Data shown as mean +/- SEM. *=p<0.05, **=p<0.01.

**Figure S5.**
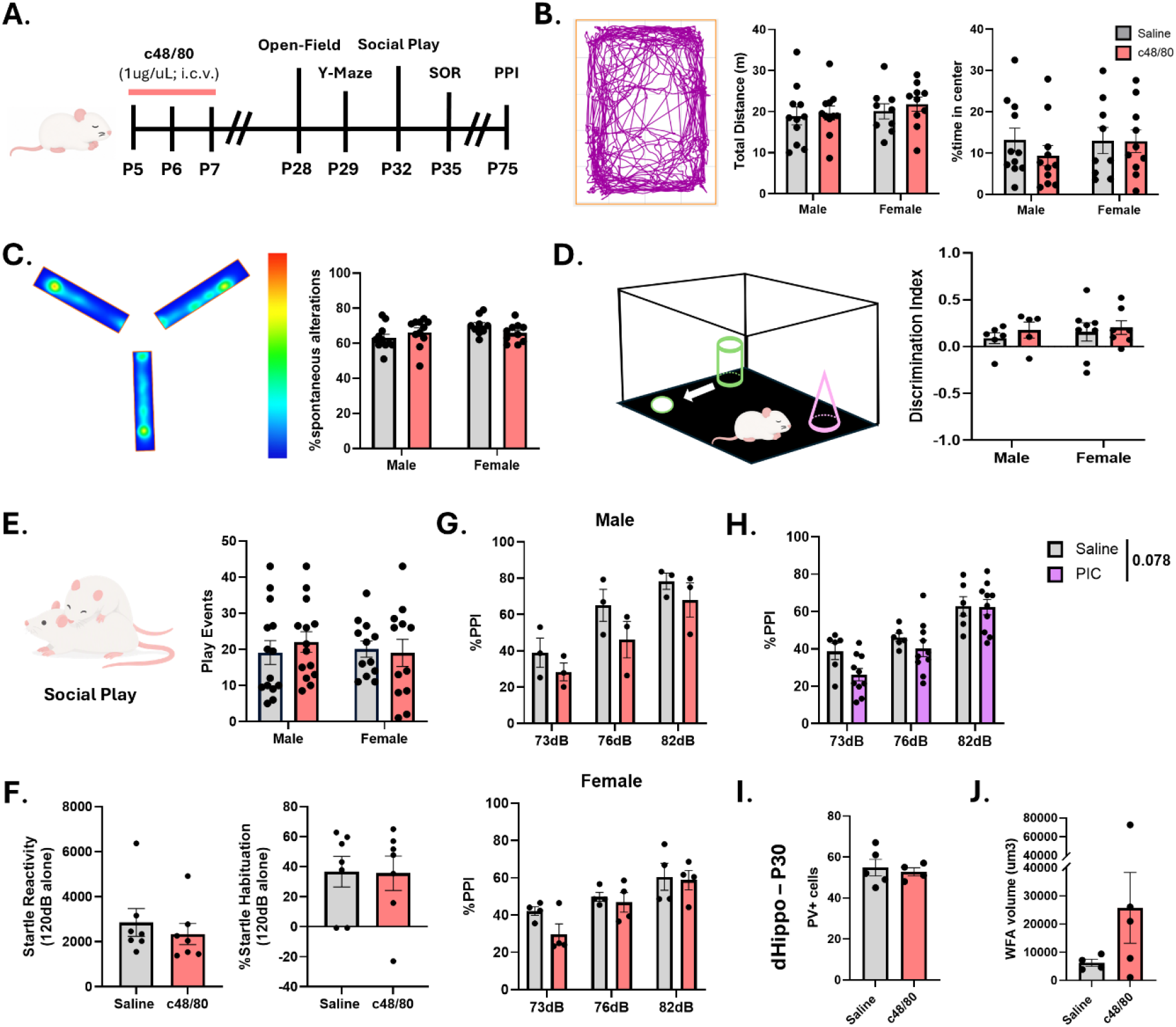
Further behavioral characterization following phMC activation. **A.** Experimental timeline for behavioral characterization. **B.** Representative open-field trace and measurements of distance traveled and percent time spent in center between treatment and sex. N=9-11 per group. **C.** Representative heatmap from Y-maze assay showing occupancy intensities with quantification of the percent of spontaneous alterations between treatment and sex. N=9-11 per group. **D.** Experimental diagram for spatial object recognition (SOR) task along with data quantifying the discrimination index between move and unmoved objects 24hrs following training. Split by treatment and sex. N=5-8 per group. **E.** Quantification of social play behavior between sex-matched conspecifics. Bar graph displays the number of play events averaged across two days. Data split by treatment and sex. N=12-16 per group. **F.** Bar graphs of startle reactivity and the percent of habituation to startle during the PPI task with data split by treatment. N=7 per group. **G.** Percent PPI data split by sex. N=3-4 per group. **H.** Percent PPI data graphed by decibel following poly I:C or saline exposure (i.p.) from P5-7, behavior evaluated at P75. N=6-10 per group. (ANOVA; F(2,42)=0.9842). Trending main effect of treatment, p=0.078. **I.** Quantification of parvalbumin (PV) cell number in the dorsal hippocampus at P30 by IHC between treatment and control. N=4-5 per group. **J.** Quantification of WFA volume by immunostaining of ventral hippocampal slices. N=4-5 per group. All data shown graphed as mean +/- SEM.

